# Macrophage-Packaged Phase-Change Nanoparticles Enable Low-Pressure Ultrasound Activation and Image-Guided Drug Delivery to Brain Tumors

**DOI:** 10.64898/2026.12.09.772472

**Authors:** Poulami Mondal, Krunal Sanjay Patel, Chanikarn Power, Nathan Caso, Christina Velez, Zhiyuan Qu, Mohammad Albuhssin, Abdulrahman Kobayter, Guohao Dai, Tao Sun

## Abstract

Phase-change nanoparticles enable ultrasound-triggered drug delivery to brain tumors, but high acoustic activation pressure thresholds and limited intracranial monitoring constrain their clinical translation. Here, we developed macrophage-packaged phase-change nanoparticles integrating tumor-directed cellular transport, focused ultrasound (FUS)-triggered drug release, and acoustic monitoring. Maleimide-functionalized poly(lactic-co-glycolic acid)–poly(ethylene glycol) nanoparticles co-encapsulated perfluorooctyl bromide and hydrophobic drugs. Maleimide functionalization increased the fraction of nanoparticle-positive macrophages approximately five- to sixfold relative to non-functionalized and maleimide-blocked controls, reaching 82.6%. FUS triggered pressure- and burst-duration-dependent release of curcumin and propofol. Macrophage-packaged nanoparticles exhibited enhanced acoustic responsiveness compared with free nanoparticles, generating nonlinear ultrasound contrast and detectable cavitation emissions at approximately 0.6 MPa at 500 kHz, within an acoustic pressure and frequency range relevant to clinical transcranial FUS applications. FUS activation of curcumin nanoparticle-loaded macrophages enhanced glioma-cell killing in vitro, while engineered macrophages retained tumor-associated accumulation in a vascularized three-dimensional blood–brain barrier/blood–tumor barrier-on-a-chip model. In mice bearing orthotopic GL261 gliomas, systemically administered engineered macrophages were detected in tumor tissue, and MRI-guided FUS generated cavitation localized to the targeted tumor. Ultraharmonic and broadband emissions correlated with the proportion of curcumin-positive engineered macrophages recovered from tumor tissue, while FUS-treated tumors exhibited increased gadolinium contrast enhancement. Together, these findings demonstrate that macrophage packaging enhances nanoparticle acoustic responsiveness while integrating cellular delivery, low-pressure ultrasound activation, and acoustic monitoring for image-guided drug delivery to brain tumors.

**Visual abstract:** 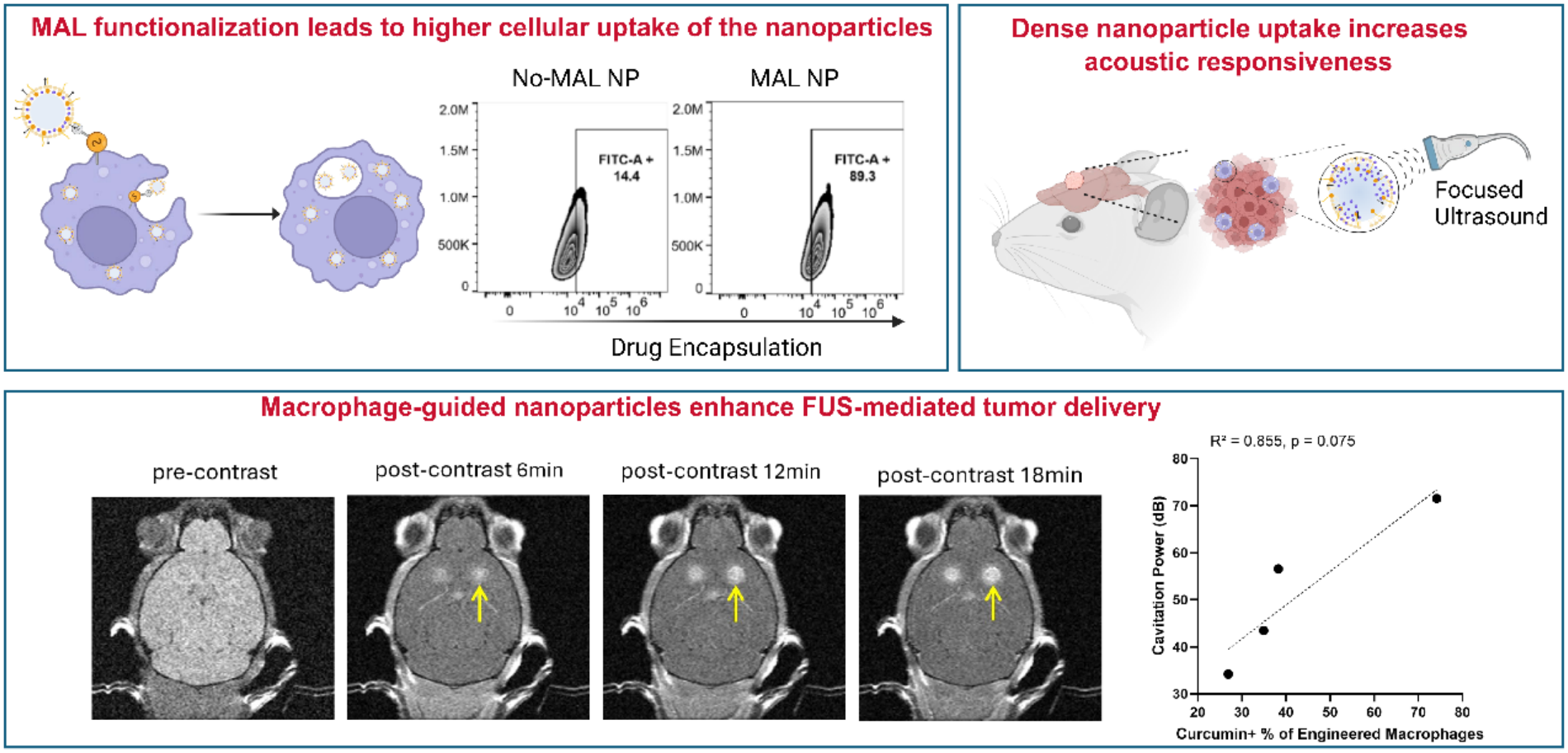

## Introduction

Precise delivery of hydrophobic therapeutics remains a persistent challenge in nanomedicine [1] due to poor aqueous solubility, rapid systemic clearance, and the lack of external control over drug release [2]. Polymeric nanoparticles based on biodegradable materials such as poly(lactic-co-glycolic acid) (PLGA) and poly(ethylene glycol) (PEG) have been extensively investigated to improve drug stability and biodistribution [3–5]. The PEGylation of these nanoparticles further extends systemic circulation time and protects the nanoparticle surface from enzymatic degradation [6,7]. However, most formulations rely on passive accumulation mechanisms such as the enhanced permeability and retention effect that offer limited temporal control, inconsistent tumor targeting, and minimal adaptability to dynamic biological environments [8]. These limitations are particularly pronounced for brain tumors and other neurological diseases, where efficient intracellular delivery and externally controlled therapeutic activation are essential for maximizing efficacy while minimizing off-target toxicity [9]. Consequently, there remains a critical need for nanoplatforms that actively target diseased tissues, enable noninvasive on-demand drug release, and provide acoustic monitoring during therapy.

Previous studies have incorporated therapeutic payloads into perfluorocarbon-containing phase-change nanodroplets to enable ultrasound-triggered drug release while simultaneously providing ultrasound contrast [10–13]. These formulations have been used to carry chemotherapeutic and other hydrophobic small-molecule payloads, with ultrasound applied to enhance local drug release and increase therapeutic exposure within tumors. The perfluorocarbon component also provides an acoustic response after activation, allowing some of these systems to function as theranostic agents for both treatment and ultrasound imaging. Therefore, these systems establish the feasibility of combining phase-change behavior with therapeutic delivery; however, they primarily rely on the nanoparticle itself for tumor delivery and do not address the limited tumor accumulation associated with passive nanoparticle transport. Immune cells, particularly macrophages, possess an innate capacity to migrate toward tumors and sites of inflammation, making them compelling vehicles for targeted drug delivery [14,15]. By transporting nanoparticles as intracellular cargo, macrophages can actively deliver therapeutics beyond the limitations of passive diffusion and enhanced permeability and retention dependent targeting [16,17]. However, passive loading often results in inefficient intracellular nanoparticle accumulation, limiting therapeutic payload and delivery efficacy [18,19]. Overcoming this limitation requires nanoparticle designs that actively promote cellular uptake [20,21]. Coupling enhanced macrophage loading with an external trigger for localized release could therefore improve both delivery efficiency and spatial control.

Focused ultrasound (FUS) offers a complementary strategy for noninvasive, spatially precise drug release [22–24]. Clinically, FUS has demonstrated utility across a range of therapeutic applications including thermal ablation [25], blood-brain barrier (BBB) opening [26–29], and neuromodulation [22,30,31], while recent preclinical studies have demonstrated its potential for nanoparticle-assisted tumor therapy [32], supporting its translational potential. Phase-change nanodroplets containing perfluorocarbons further enable acoustic droplet vaporization (ADV), in which ultrasound-induced phase transition generates mechanical stress that disrupts the polymer matrix and releases encapsulated drug on demand [33–35]. Perfluorooctyl bromide (PFOB) is particularly well suited because of its stability, favorable vaporization threshold, biocompatibility, and echogenicity [36]. However, many phase-change nanoplatforms require high acoustic pressures and provide limited real-time monitoring [37,38], challenges that are especially relevant for transcranial applications where minimizing acoustic exposure is critical.

Here, we developed maleimide (MAL)-functionalized PLGA–PEG phase-change nanoparticles that integrate macrophage-mediated transport, low-pressure FUS activation, and acoustic monitoring. In contrast to conventional drug-loaded phase-change nanodroplets, our approach packages these nanoparticles within tumor-homing macrophages, combining cell-mediated transport with intracellular acoustic activation and cavitation-based monitoring within a single delivery platform. Surface maleimide groups were incorporated to enhance nanoparticle binding and uptake through interactions with accessible cellular thiols. This chemistry transforms macrophages from incidentally loaded carriers into densely packed delivery vehicles, substantially increasing intracellular nanoparticle payload. Following macrophage internalization, the nanoparticles retained acoustic responsiveness, generating nonlinear ultrasound contrast and passive cavitation emissions. Notably, macrophage loading enhanced acoustic responsiveness, enabling activation at approximately 0.6 MPa at 500 kHz and room temperature rather than the higher pressures and near-physiological temperatures reported in existing literature [39]. To evaluate the platform as a carrier for hydrophobic therapeutics, we incorporated two distinct hydrophobic payloads with different biological applications. Curcumin [40–43] was selected as the primary therapeutic payload because of its hydrophobicity and reported anticancer activity relevant to glioma treatment. Propofol [30,43,35] was incorporated as a second, chemically distinct hydrophobic compound to evaluate whether the phase-change nanoparticle platform could accommodate and acoustically release different hydrophobic payloads.

We evaluated ultrasound-triggered drug release and glioma-cell killing in vitro, together with tumor-associated macrophage accumulation under flow in a vascularized blood-brain barrier/blood-tumor barrier-on-a-chip model. In mice bearing bilateral orthotopic GL261 gliomas, we further assessed tumor delivery following systemic administration of nanoparticle-loaded macrophages and localized acoustic activation during MRI-guided FUS. Cavitation emissions were associated with the proportion of curcumin-positive engineered macrophages recovered from tumor tissue, while paired MRI analysis revealed significantly greater gadolinium enhancement in FUS-treated tumors at 12 and 18 minutes following contrast administration. Together, these studies establish a cellular platform that combines intracellular drug carriage, ultrasound-triggered release at brain-compatible ultrasound intensity and spatially resolved acoustic monitoring for brain tumor delivery.

## Results

### Co-encapsulation of hydrophobic drugs and PFOB yields nanosized spherical phase-change nanoparticles

Nanoparticles encapsulating propofol [36] or curcumin [40,43], with and without PFOB co-encapsulation, were characterized by dynamic light scattering (DLS). PFOB co-encapsulation consistently increased particle diameter across both formulations, consistent with liquid perfluorocarbon core formation (Table 1).

**Table 1:** Physicochemical characterization and encapsulation efficiency (EE) of poly (lactic-co-glycolic acid)-poly (ethylene glycol)-maleimide (PLGA-PEG-MAL) nanoparticle formulations with and without perfluorooctyl bromide (PFOB) co-encapsulation.

| **Formulation** | **Active agent** | **Co-encapsulant** | **Diameter (nm)** | **PDI** | **EE (%)** |
|---|---|---|---|---|---|
| Single | Propofol | — | 181.5 ± 9.33 | 0.26 ± 0.01 | 22.9 ± 1.0 |
| Co-loaded | Propofol | PFOB | 325.1 ± 6.11 | 0.12 ± 0.03 | 15.2 ± 2.9 |
| Single | Curcumin | — | 239.2 ± 1.91 | 0.17 ± 0.02 | 43.8 ± 9.5 |
| Co-loaded | Curcumin | PFOB | 362.9 ± 8.57 | 0.27 ± 0.02 | 15.7 ± 1.4 |

PFOB co-encapsulation reduced EE for both propofol and curcumin formulations, potentially reflecting changes in drug partitioning during nanoprecipitation (Fig. 1 B-D). Transmission electron microscopy (TEM) imaging confirmed that all formulations produced well-defined, spherical nanoparticles with smooth surface morphology and no evidence of aggregation or structural irregularity. Particle dimensions observed by TEM were in reasonable agreement with DLS measurements. Because negative staining does not resolve chemical composition, PFOB incorporation was assessed by the PFOB-dependent increase in hydrodynamic diameter (Table 1) and by the acoustic measurements described below (Fig. 1E-G).

**Figure 1:**
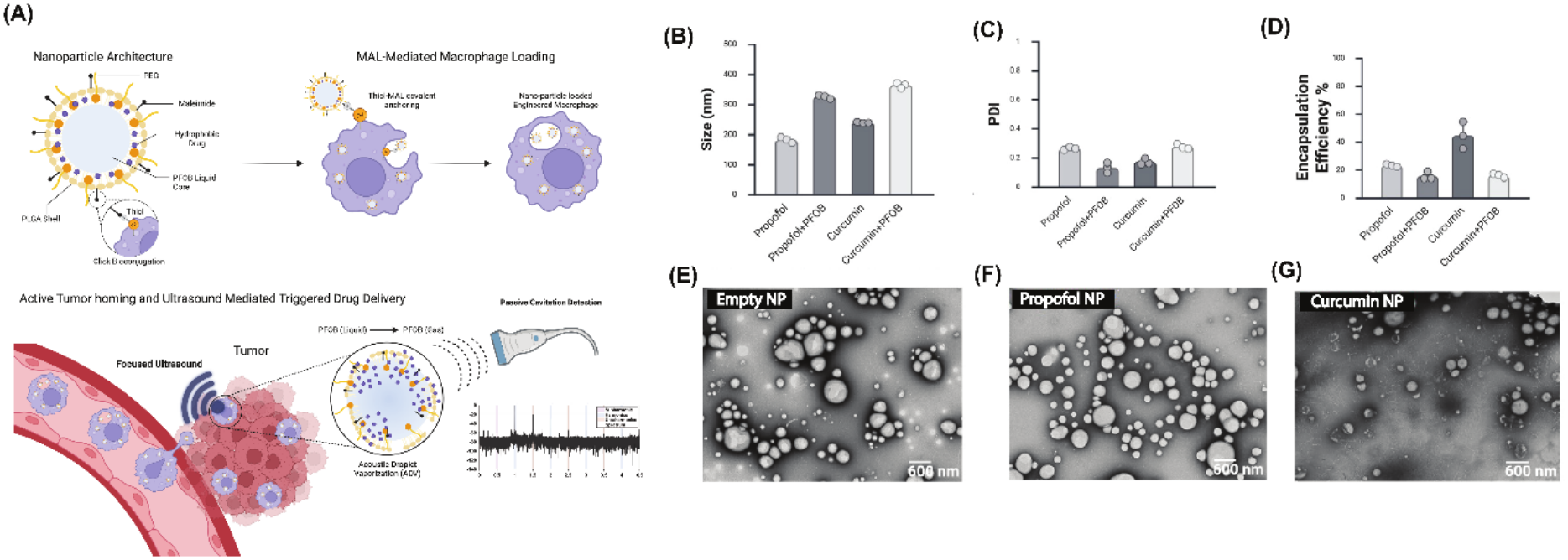
Nanoparticle formulation and physicochemical characterization. (A) Schematic of the focused ultrasound (FUS)-activated macrophage carrier system for drug delivery. (B) Dynamic light scattering (DLS) size distribution. (C) Polydispersity index (PDI). (D) Drug encapsulation efficiency (EE) (n=3). (E–G) Transmission electron microscopy (TEM) images showing nanoparticle morphology. Quantitative data are presented as mean ± standard deviation (SD). DLS measurements were performed using three (n=3) technical replicates. Abbreviations: DLS, dynamic light scattering; EE, encapsulation efficiency; FUS, focused ultrasound; MAL, maleimide; PDI, polydispersity index; PEG, poly(ethylene glycol); PFOB, perfluorooctyl bromide; PLGA, poly(lactic-co-glycolic acid); SD, standard deviation; TEM, transmission electron microscopy.

### FUS-triggered drug release enhances glioma cytotoxicity while maintaining safety in brain pericytes

We then evaluated ultrasound-triggered drug release from PFOB-loaded PLGA-PEG nanoparticles across a range of acoustic pressures and burst durations. CNPs demonstrated a low release of ∼0.7–1.2% at 50 ms, increasing to ∼8.0–10.6% at 150 ms at 1.5 MPa (Fig. 2A). Propofol-loaded nanoparticles achieved ∼34–37% and 90–97% release with 50 and 100 ms bursts, respectively, at 1.5 MPa (Fig. 2B). Although absolute curcumin release was lower than propofol, both formulations demonstrated consistent pressure and burst duration dependent acoustic responsiveness. Time-matched no-FUS controls, in which nanoparticle suspensions were layered with hexane and held at room temperature for 1, 2, and 3 min, showed no detectable drug signal in the hexane phase (Supplementary Fig. S3), indicating that the release measured in Fig. 2A–B was ultrasound-dependent and not due to passive partitioning or leakage over the same period. Additionally, bulk culture temperature measurements performed under the highest FUS exposure condition (500 kHz, 1.5 MPa, 150 ms burst length, 4 Hz, 60 s) showed no detectable temperature increase, suggesting minimal bulk heating under the tested conditions.

**Figure 2:**
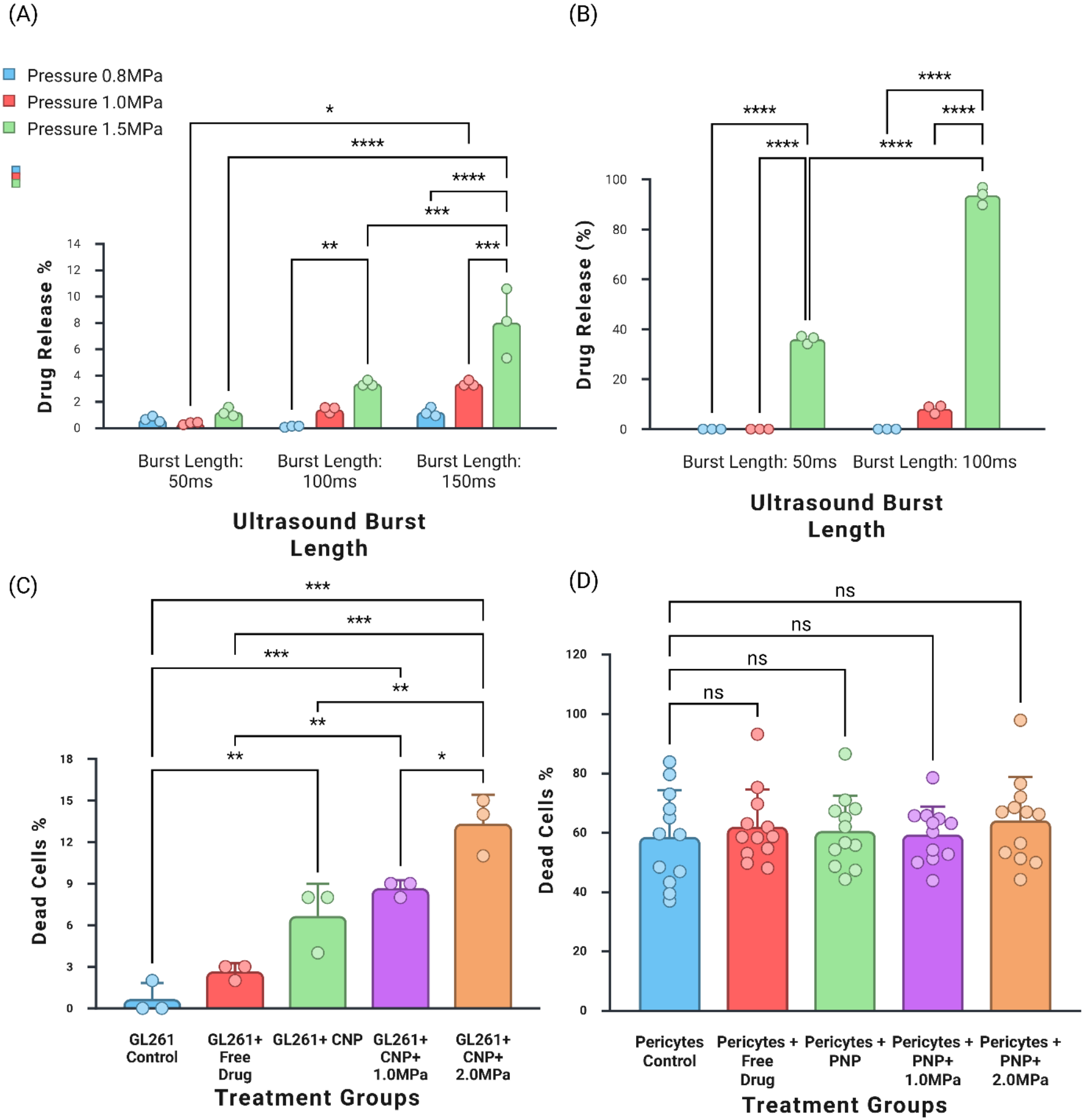
Ultrasound-triggered drug release and biological effects of the nanoparticle system. (A) Curcumin release profile. (B) Propofol release profile. Drug-release experiments were performed at 500 kHz using the indicated acoustic pressures and burst durations for 60 s (n = 3 measurements per condition). Statistical comparisons for drug-release experiments were performed using two-way analysis of variance (ANOVA) followed by Tukey’s multiple-comparisons test. (C) Effect of focused ultrasound (FUS)-triggered curcumin release on GL261 glioma cell viability. (D) Effect of FUS-triggered propofol release on human brain pericyte viability. Cell-viability experiments were performed using three independent replicates (n = 3) and assessed 24 h after treatment. Statistical comparisons for panels C and D were performed using one-way ANOVA followed by Tukey’s multiple-comparisons test. Data are presented as mean ± SD. Abbreviations: ANOVA, analysis of variance; CNP, curcumin-loaded nanoparticle; FUS, focused ultrasound; ns, not significant; PNP, propofol-loaded nanoparticle; SD, standard deviation.

To evaluate the functional consequence of FUS-triggered drug release in a biologically relevant context, we assessed the cytotoxicity of the CNPs in GL261 murine glioma cells, and the safety profile of propofol-loaded nanoparticles in human brain pericytes to evaluate off-target cytotoxic effects in healthy neural tissue [44,45]. FUS-triggered curcumin release significantly increased GL261 cell death compared with non-FUS conditions, demonstrating enhanced in vitro cytotoxicity following acoustic activation (Fig. 2C). Propofol-loaded nanoparticles produced no significant cytotoxicity relative to untreated controls at 24 hours under equivalent FUS conditions, confirming that acoustically triggered propofol release does not produce meaningful off-target toxicity in healthy brain-relevant cells (Fig. 2D).

### MAL functionalization significantly improves macrophage loading and FUS-triggered glioma cell killing

Macrophages incubated with free curcumin showed negligible uptake, demonstrating the role of nanoparticle-mediated delivery in enhancing intracellular curcumin accumulation (Fig. 3B). To assess the contribution of the terminal maleimide (MAL) group to cellular internalization, we evaluated RAW 264.7 macrophage uptake of CNPs engineered with or without the MAL moiety, and CNPs with MAL groups chemically blocked using excess cysteine. The MAL group undergoes Michael-type addition with thiols on macrophage surface proteins, forming stable thioether bonds that enhance particle–cell interactions and phagocytic uptake. CNPs lacking MAL or with cysteine-blocked MAL showed low uptake (16.6 ± 2.2% and 14.1 ± 2.9%, respectively), whereas MAL-functionalized CNPs reached 82.6 ± 6.9% fluorescence-positive cells (Fig. 3C). These findings validate the critical role of surface-exposed MAL groups in promoting thiol-mediated attachment and engulfment, highlighting this chemistry as a key determinant of macrophage loading efficiency. Confocal microscopy further validated the quantitative flow cytometry results, with MAL-functionalized CNPs showing substantially stronger intracellular fluorescence than CNPs without MAL or with cysteine-blocked MAL (Fig. 3C). The bright, punctate cytoplasmic signal was consistent with vesicular internalization following phagocytic uptake. Following confirmation of CNP internalization, CNP-loaded RAW 264.7 macrophages were exposed to FUS at 0.5 and 1.5 MPa. Without FUS, macrophages showed faint curcumin fluorescence, whereas FUS induced intracellular CNP enlargement indicative of phase-change of the core, 1.5 MPa producing more extensive particle growth (Fig. 3E). Macrophage viability remained above 92% at 0, 4, and 24 h following CNP loading, with no significant differences between CNP-loaded and unloaded macrophages (Fig. S4). Furthermore, CNP-loaded macrophages maintained approximately 90% viability immediately and 24 h after FUS exposure at 0.5 and 1.0 MPa, indicating that nanoparticle loading and the tested ultrasound conditions were well tolerated by the carrier cells (Fig. S5). To assess therapeutic effects, CNP-loaded macrophages were combined with GL261 cells and then exposed to FUS prior to plating for 24 hours. Fluorescence imaging showed progressive loss of GL261 fluorescence, cell rounding, and detachment following FUS activation, with no cytotoxicity in control groups. Quantitative analysis confirmed pressure-dependent reductions in GL261 viability, with the strongest effect at 1.5 MPa at 24 hours (Fig. 3F).

**Figure 3:**
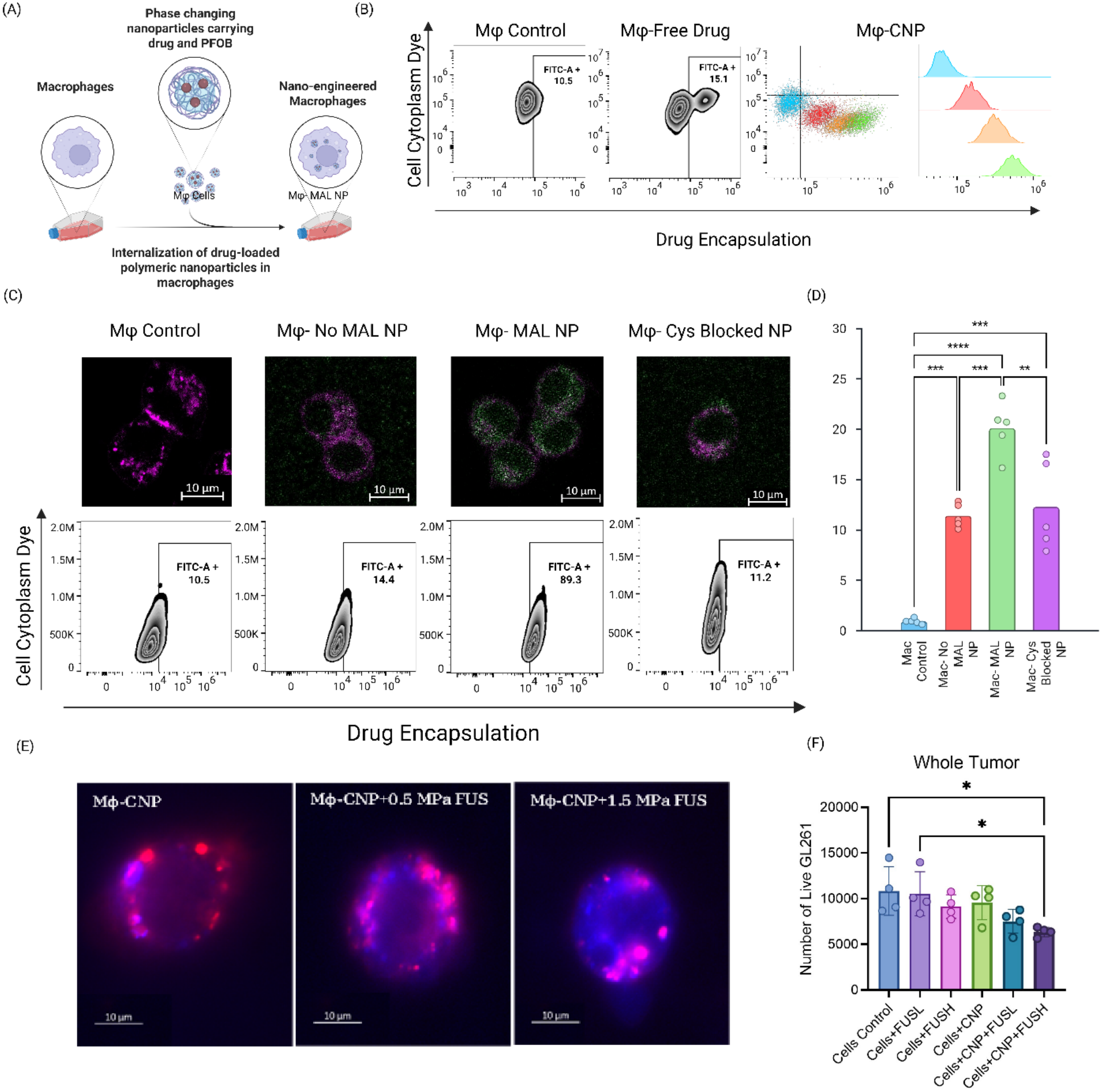
Macrophage nanoparticle uptake and FUS-mediated drug-delivery validation. (A) Schematic illustrating macrophage uptake and internalization of nanoparticles. (B) Flow-cytometry analysis showing dose-dependent macrophage uptake of nanoparticles compared with free-drug (curcumin) controls (n = 5 independent replicates). (C) Representative fluorescence microscopy images and corresponding flow-cytometry data demonstrating the effect of maleimide (MAL) functionalization on nanoparticle uptake compared with non-functionalized and MAL-blocked nanoparticles (n = 5 independent replicates). (D) Quantification of intracellular curcumin fluorescence intensity derived from microscopy images (n = 5 independent replicates). (E) Representative fluorescence microscopy images of curcumin-loaded nanoparticle (CNP)-loaded macrophages following focused ultrasound (FUS) exposure at 0.5 and 1.5 MPa. (F) Representative fluorescence microscopy images and quantitative analysis of GL261 viability following FUS exposure of a mixed suspension containing CNP-loaded macrophages and GL261 cells at a 10:1 macrophage-to-GL261 ratio, followed by 24 h culture (n = 4 independent replicates). Statistical comparisons were performed using one-way analysis of variance (ANOVA) followed by Tukey’s post hoc multiple-comparisons test. Data are presented as mean ± SD. Abbreviations: ANOVA, analysis of variance; CNP, curcumin-loaded nanoparticle; FITC-A, fluorescence signal area in the fluorescein isothiocyanate detection channel; FUS, focused ultrasound; MAL, maleimide; NP, nanoparticle; SD, standard deviation.

### Nanoparticle loaded engineered macrophages retained tumor-homing capability

Static co-culture models cannot capture the vascular flow and transendothelial migration needed for macrophages to reach a brain tumor *in vivo*. Therefore, we evaluated the migration of the macrophages in a 3D BBB-on-a-chip model under more physiologically relevant conditions. Co-culture of astrocytes, pericytes, endothelial cells, and GFP-4T1 tumor cells within the fibrin hydrogel produced interconnected, self-organized vascular networks over 7 to 10 days of culture [46] (Fig. S2). We selected 4T1 breast cancer cells specifically because they represent a well-established model of metastatic disease (breast cancer) with a strong, well-documented propensity for secondary colonization of the brain, allowing evaluation of macrophage homing beyond primary brain tumors. Hoechst-labeled, CNP-loaded macrophages (cyan) were introduced into the vascularized, low-density GFP-4T1 (5K) microfluidic model and tracked for 120 minutes (Fig S2 and Fig. 4). At baseline (t = 0 min), engineered macrophages (cyan) were observed within the vascularized model alongside tdTomato-labeled endothelial cells (red) and GFP-4T1 tumor cells (green) (Fig. 4A). By t = 120 minutes, a tumor-associated region near macrophage accumulation (yellow dashed oval) showed reduced GFP-4T1 fluorescence relative to baseline. This reduction persisted through t = 120 minutes, indicating macrophage–tumor interaction within ∼90 minutes of introduction and throughout the imaging period. This effect was spatially restricted to tumor cells near macrophages, while distal cells retained stable fluorescence, suggesting localized macrophage–tumor interactions rather than a global change. At the low-density 4T1 seeding condition (5,000 cells/mL), the localized fluorescence decline over the imaging period was associated with preferential tumor-associated macrophage accumulation. Quantitative analysis further supported these observations, showing a strong inverse correlation between macrophage accumulation on cancer cells (GFP) tumor signal over time (ρ = −0.92), while macrophage accumulation was substantially greater in cancer-containing chips than in no-cancer controls (Figure 4B–C).

**Figure 4.**
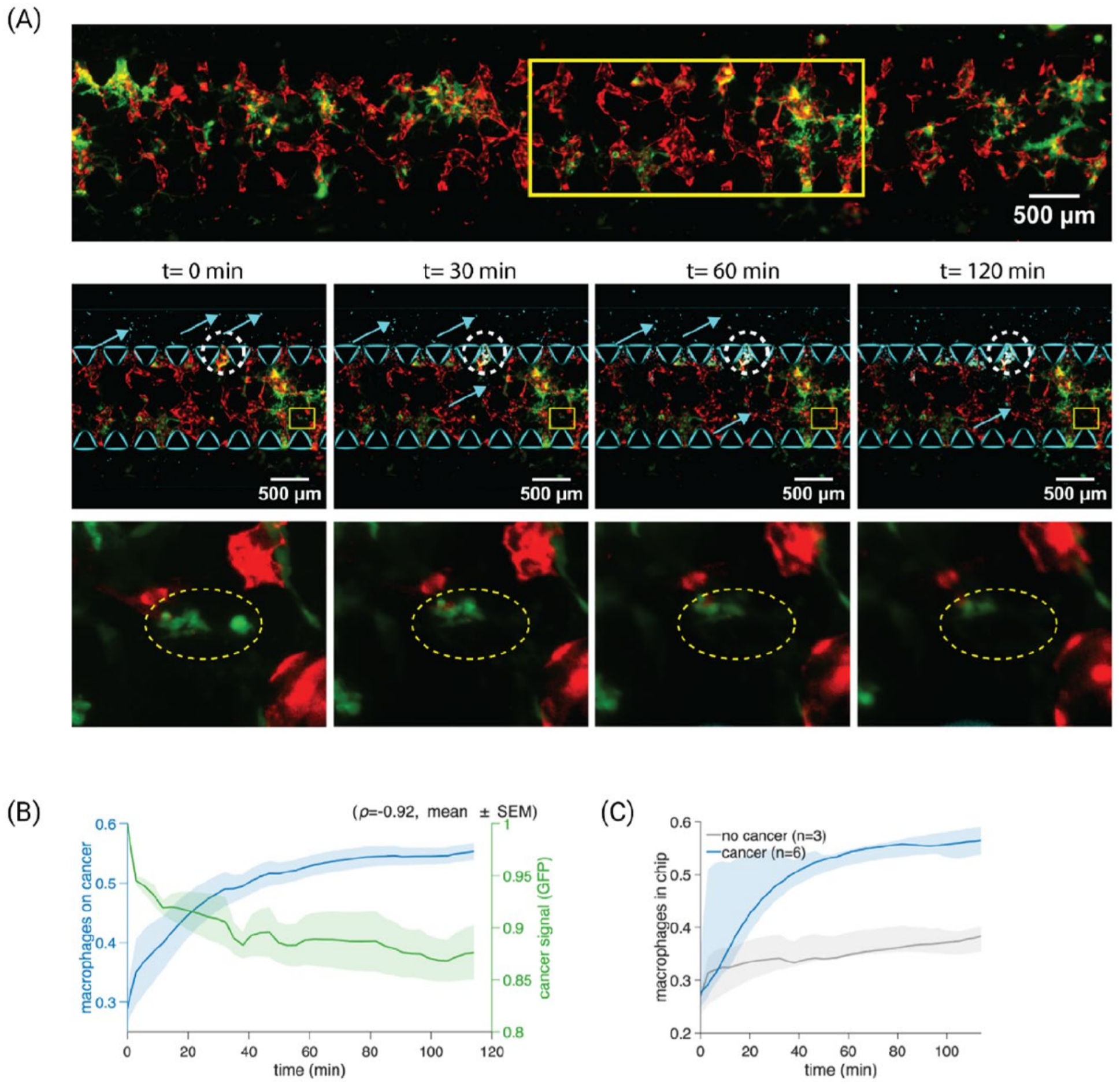
Macrophage-mediated tumor-associated accumulation in a vascularized blood–brain barrier (BBB)-on-a-chip model. (A) Representative time-lapse fluorescence images of Hoechst-labeled, curcumin-loaded nanoparticle (CNP)-carrying macrophages introduced into a vascularized BBB-on-a-chip model containing low-density GFP-expressing 4T1 tumor cells, acquired at t = 0, 30, 60, and 120 min. Hoechst fluorescence is pseudo-colored cyan, with blue arrows indicating representative labeled macrophages. White dashed circles highlight representative regions of macrophage accumulation, while yellow boxes identify regions of interest (ROIs) shown at higher magnification below. Yellow dashed ovals in the magnified images indicate a representative tumor-associated region exhibiting progressive changes in GFP-4T1 fluorescence over time. (B) Quantification of macrophage accumulation in tumor-associated regions (blue) and corresponding GFP tumor fluorescence (green) over time, showing an inverse correlation (ρ = −0.92; n = 6; mean ± standard error of the mean [SEM]). (C) Quantification of macrophage accumulation in tumor-containing (blue, n = 6) and tumor-free (gray, n = 3) microfluidic models over the 120-min imaging period (mean ± SEM). Abbreviations: BBB, blood–brain barrier; CNP, curcumin-loaded nanoparticle; GFP, green fluorescent protein; ROI, region of interest; SEM, standard error of the mean.

### Macrophage loading lowers the acoustic activation threshold of phase-change nanoparticles

Additionally, PFOB-loaded CNPs generated strong B-mode and nonlinear ultrasound contrast following FUS activation, whereas PFOB-free CNPs produced signals comparable to the PBS control, confirming that acoustic activity originated from the perfluorocarbon core (Figure 5A). Nonlinear contrast mode exhibited particularly pronounced enhancement, consistent with sustained nonlinear bubble oscillation. Following macrophage internalization, CNPs retained their acoustic responsiveness. Additional PCD measurements demonstrated that CNP-loaded macrophages retained characteristic harmonic and ultraharmonic acoustic emissions 4 h after nanoparticle loading in vitro, with corresponding acoustic activity detected in vivo approximately 4 h after systemic macrophage administration (Fig. S8). FUS-activated CNP-loaded macrophages produced robust contrast enhancement in both imaging modes, whereas untreated macrophages and macrophages without CNPs generated only background signal. Notably, the resulting contrast approached that of a 100× diluted clinical lipid microbubble formulation, demonstrating that intracellular phase-change nanoparticles remain acoustically active and generate clinically relevant ultrasound contrast after cellular uptake. Passive cavitation detection [47] across 0.5, 1.0, and 1.5 MPa further revealed pressure-dependent cavitation activity in CNP-loaded macrophages (Figure 5B-D). At 0.5 MPa, cavitation spectra were indistinguishable from controls, indicating sub-threshold activation. At 1.0 MPa, distinct subharmonic (f/f₀ = 0.5), ultraharmonic (f/f₀ = 1.5), and harmonic (f/f₀ = 2.0) peaks emerged exclusively in CNP-loaded macrophages, consistent with the onset of stable cavitation. Increasing the pressure to 1.5 MPa produced a marked elevation of the broadband noise floor, together with prominent harmonic peaks, indicating the coexistence of stable and inertial cavitation. Quantification of broadband, harmonic, and ultraharmonic emissions across a continuous pressure sweep (0.4-1.5 MPa) demonstrated a sharp increase in cavitation activity beginning at approximately 0.6-0.7 MPa, while media-only and cell-only controls remained near baseline throughout the entire pressure range. Collectively, these findings demonstrate that macrophage loading preserves and enhances nanoparticle acoustic responsiveness, with detectable cavitation activity beginning at approximately 0.6–0.7 MPa. Compared with free CNPs, CNP-loaded macrophages generated stronger acoustic emissions under matched exposure conditions (Fig. S9). The ability to achieve acoustic activation under low-pressure, brain-compatible ultrasound exposures represents a key advantage for transcranial applications, where minimizing acoustic pressure is critical for safe and clinically translatable therapy.

**Figure 5:**
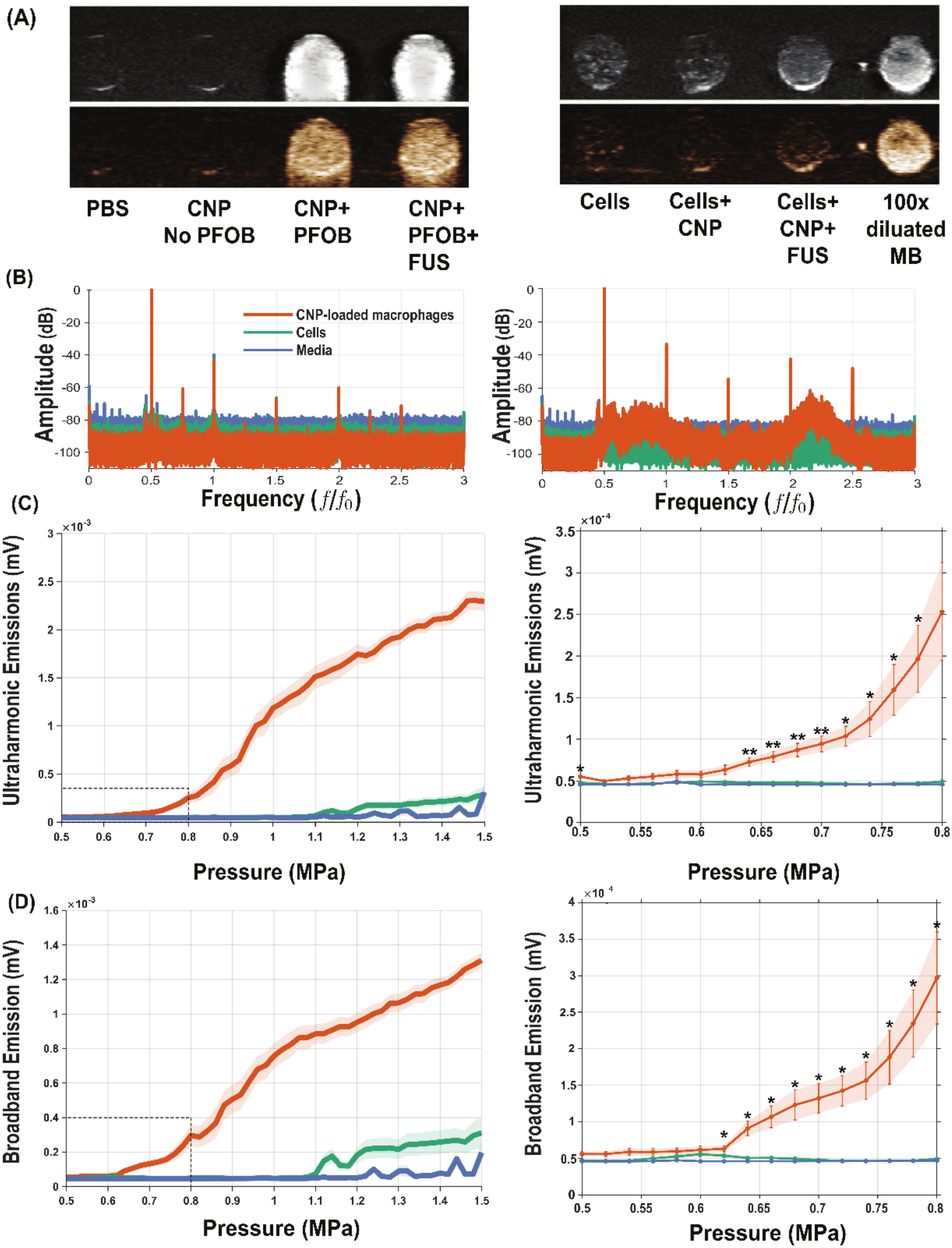
Acoustic characterization of curcumin-loaded nanoparticle (CNP)-loaded macrophages. (A) B-mode (top row) and nonlinear contrast (bottom row) ultrasound images of free CNPs and CNP-loaded macrophages. (B) Representative passive cavitation detection (PCD) frequency spectra (f₀ = 500 kHz) for CNP-loaded macrophages, cells only, and media at 0.5 and 1.0 MPa. (C) Ultraharmonic emissions as a function of acoustic pressure over the full range (0.5–1.5 MPa) and low-pressure regime (0.5–0.8 MPa). (D) Broadband emissions across the same pressure ranges. PCD measurements were performed across three independent experimental replicates (n = 3). Data are presented as mean ± SD. Statistical comparisons were performed using one-way ANOVA followed by Tukey’s multiple-comparisons test. Abbreviations: ANOVA, analysis of variance; CNP, curcumin-loaded nanoparticle; FUS, focused ultrasound; MB, microbubble; PBS, phosphate-buffered saline; PCD, passive cavitation detection; PFOB, perfluorooctyl bromide; SD, standard deviation.

### Engineered macrophages support enhanced tumor contrast delivery and localized cavitation in vivo

*In vivo* evaluation was performed in the bilateral GL261 glioma model, with MRI-guided FUS applied to one tumor while the contralateral tumor served as an internal control (Fig. 6A). T2- and T2*-weighted MRI enabled visualization of the intracranial tumors and accurate FUS targeting (Fig. 6B). Following gadolinium administration, serial T1-weighted imaging revealed greater contrast enhancement in FUS-treated tumors compared with contralateral controls. Although no significant difference was observed at 6 min (adjusted p = 0.1353), FUS-treated tumors exhibited significantly greater enhancement at 12 min (adjusted p = 0.0311) and 18 min (adjusted p = 0.0318), as determined by paired two-tailed t-tests with Holm–Šídák correction (n = 3 animals; Fig. 6C–D). These findings suggest increased contrast-agent delivery to FUS-treated tumors. Passive cavitation detection confirmed acoustic activation during FUS (Fig. 6E), and the proportion of curcumin-positive engineered macrophages within the tumor showed strong positive relationships with the 1st ultraharmonic (R² = 0.963, p = 0.019), 4th ultraharmonic (R² = 0.981, p = 0.009), and broadband cavitation signal (R² = 0.956, p = 0.022) (Fig. 6F), indicating that greater accumulation of nanoparticle-loaded macrophages was associated with stronger cavitation activity (n=4 independent animals). Flow cytometry further confirmed the presence of total, VivoTrack-positive, and curcumin-positive/VivoTrack-positive macrophages within tumor tissue, with higher counts observed in FUS-treated tumors than in contralateral controls (Fig. 6G). To further characterize the tissue distribution of systemically administered engineered macrophages, flow-cytometric analysis was performed on the FUS-treated tumor, left and right hypothalamic regions, liver, heart, and spleen (n = 4 animals; Fig. S7). VivoTrack-positive engineered macrophages and curcumin-positive engineered macrophages were detected across the analyzed tissues, including the FUS-treated tumor. Engineered macrophage counts were also prominent in the spleen, indicating peripheral accumulation following systemic administration. Additionally, CD11b+Ly6G+ neutrophils, CD11b+Ly6G− myeloid cells, and F4/80+ macrophages were quantified across tissues to characterize their immune-cell composition. Together, these exploratory findings provide preliminary evidence of the organ distribution of engineered macrophages and associated curcumin fluorescence following systemic administration. Passive cavitation imaging spatially localized acoustic activity to the FUS-targeted tumor (Fig. 6H), while cavitation power also increased with the proportion of curcumin-positive engineered macrophages (R² = 0.855, p = 0.075; Fig. 6I). Together, these results show that engineered macrophages reached the tumor, retained nanoparticle cargo, and generated localized cavitation that was associated with macrophage abundance and increased contrast delivery at the FUS-treated site.

**Figure 6:**
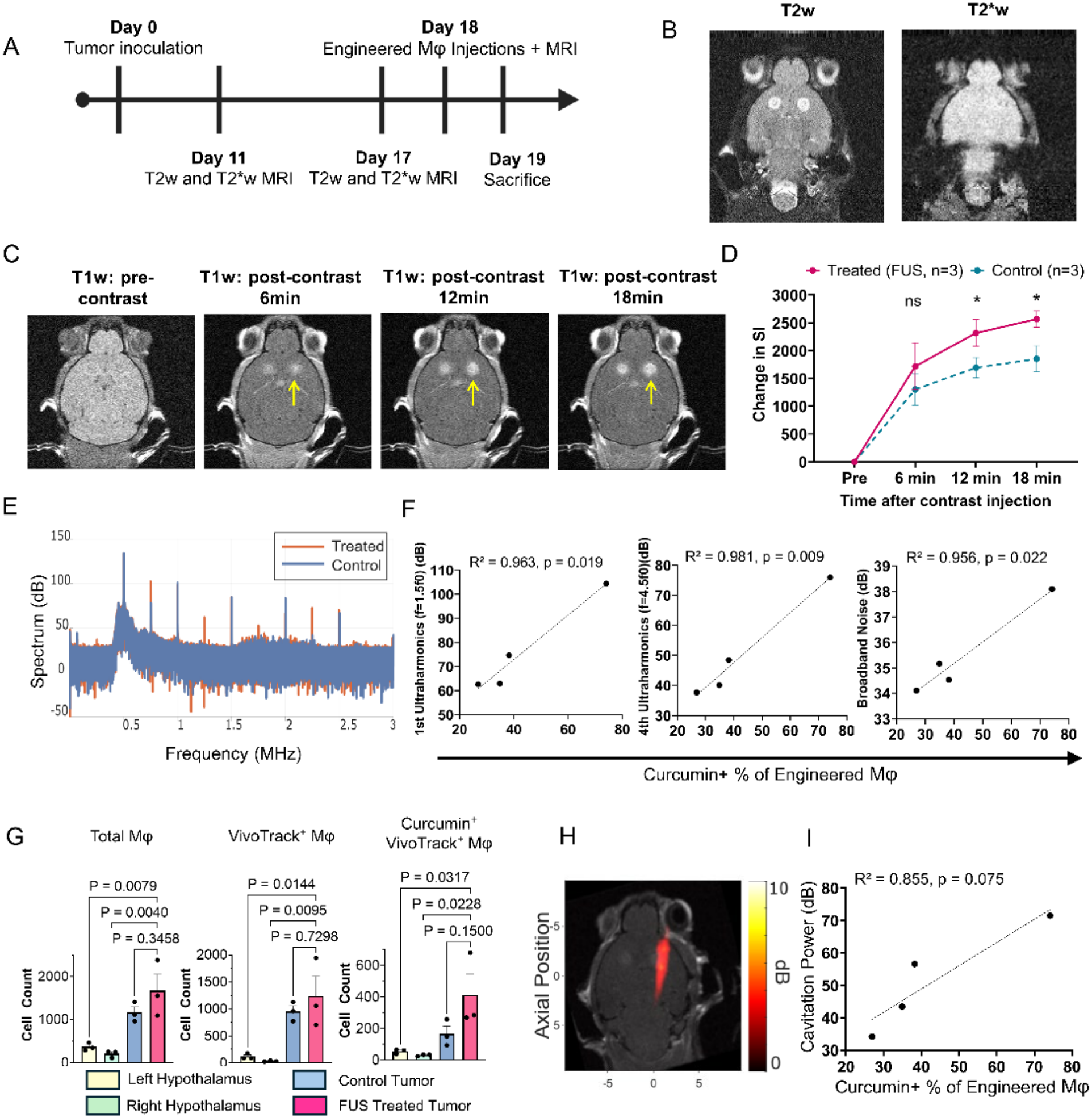
In vivo evaluation of macrophage-mediated nanoparticle delivery and focused ultrasound (FUS) activation in an orthotopic glioma model. (A) Experimental timeline showing tumor inoculation on Day 0, baseline magnetic resonance imaging (MRI) on Day 17, treatment followed by MRI on Day 18, and tissue collection on Day 19. (B) T2- and T2*-weighted MR images used for tumor localization and assessment of treatment-associated susceptibility changes. (C) T1-weighted images acquired before and at 6, 12, and 18 min after gadolinium administration. (D) Quantification of background-corrected gadolinium-associated tumor signal-intensity enhancement in FUS-treated and contralateral control tumors following contrast administration (n = 3 paired animals). Statistical comparisons were performed using paired two-tailed t-tests with Holm–Šídák correction for multiple comparisons. Significantly greater enhancement was observed in FUS-treated tumors at 12 min (adjusted p = 0.0311) and 18 min (adjusted p = 0.0318), but not at 6 min (adjusted p = 0.1353). Data are presented as mean ± SEM. (E) Representative passive cavitation detection (PCD) spectrum during FUS exposure. (F) Correlations between the percentage of curcumin-positive engineered macrophages and acoustic emission metrics, including first ultraharmonic, fourth ultraharmonic, and broadband noise. (G) Flow-cytometric quantification of total macrophages, engineered macrophages, and curcumin-positive macrophages in brain tissue compartments, contralateral/control tumor, and FUS-treated tumor (n = 3/group). (H) Representative passive cavitation imaging (PCI) map overlaid on MR images; color scale represents cavitation intensity in decibels (dB). (I) Correlation between the percentage of curcumin-positive engineered macrophages and integrated PCI power. Regression analyses were performed using data from n = 4 independent animals. Abbreviations: dB, decibel; FUS, focused ultrasound; MR, magnetic resonance; MRI, magnetic resonance imaging; ns, not significant; PCD, passive cavitation detection; PCI, passive cavitation imaging; SEM, standard error of the mean.

## Discussion

This study establishes an intracellular phase-change nanoparticle platform for macrophage-mediated drug delivery to brain tumors that integrates ultrasound-triggered drug release and acoustic imaging within a single theranostic system. Using a PLGA-PEG-MAL architecture, we achieved stable co-encapsulation of hydrophobic drugs and PFOB while preserving colloidal stability and acoustic responsiveness. Most notably, intracellular localization fundamentally reduced the acoustic activation threshold to approximately 0.6 MPa at 500 kHz compared with free CNPs under matched in vitro ultrasound conditions (Fig S9). This therefore extends phase-change nanoparticle activation into a low-pressure regime not previously achieved by conventional formulations [39], enabling activation under low-pressure ultrasound exposures compatible with transcranial FUS applications. Unlike conventional phase-change nanoparticles that function primarily as extracellular drug carriers, intracellular localization transforms macrophages into ultrasound-responsive therapeutic carriers capable of on-demand intracellular drug release, and providing acoustic feedback.

The retention of acoustic responsiveness after macrophage internalization demonstrates that intracellular localization does not impair PFOB-dependent acoustic activation, enabling engineered macrophages to function simultaneously as drug carriers and ultrasound-visible reporters of therapeutic activation. The lowered cavitation threshold appears to arise from the unique intracellular environment created following macrophage uptake. Ultrasound-triggered drug release showed a strong dependence on acoustic pressure and burst duration and coincided with cavitation activity, consistent with a cavitation-associated release process [42,43]. PCD measurements revealed both ultraharmonic and broadband emissions, consistent with stable and inertial cavitation activity, respectively. The distinct release profiles of propofol and curcumin indicate that ultrasound-triggered release is payload dependent, although the physicochemical factors responsible for these differences remain unclear. Following macrophage internalization, the nanoparticles retained robust nonlinear imaging contrast and passive cavitation signatures, indicating that endolysosomal localization does not impede phase transition. Together, these findings demonstrate that intracellularly localized nanoparticles remain acoustically responsive, while the mechanisms underlying payload-dependent release and low-pressure acoustic activation require further investigation.

A distinguishing feature of this platform is the use of maleimide-mediated thiol chemistry to enhance intracellular nanoparticle loading. Surface MAL functionalization increased nanoparticle uptake relative to control particles in both RAW264.7 and J774A.1 macrophages (Fig. S1). The two lines differed in baseline and cysteine-blocked uptake, which likely reflects cell-line-specific differences in phagocytic and endocytic pathways, and the thiol-maleimide mechanism was supported by the RAW264.7 data. Whether this strategy applies to other macrophage types, including primary macrophages, remains to be established. However, unlike passive phagocytic loading or membrane-disruptive approaches such as electroporation [48–49], this approach provides a robust and reproducible means of engineering intracellular nanoparticle content while preserving cellular integrity and function. Consistent with this, engineered macrophages retained tumor-homing capability within a vascularized BBB-on-a-chip model. By incorporating physiological perfusion and endothelial barriers, the BBB-on-a-chip addresses key limitations of static co-culture models and demonstrates that nanoparticle-loaded macrophages remain capable of vascular navigation and tumor localization under physiologically relevant conditions, supporting the translational potential of this delivery strategy.

Beyond therapeutic delivery, intracellular phase-change nanoparticles generated robust ultrasound contrast together with pressure-dependent passive cavitation signatures following activation. The retention of acoustic responsiveness after macrophage internalization demonstrates that endolysosomal sequestration does not impair PFOB vaporization, enabling engineered macrophages to function simultaneously as drug carriers and ultrasound-visible reporters of therapeutic activation. Pressure-dependent cavitation further revealed a controllable transition from stable to inertial cavitation, establishing a quantitative acoustic fingerprint of intracellular activation. This tunable acoustic response provides the flexibility to balance controlled drug release with more aggressive therapeutic activation while simultaneously confirming nanoparticle activation in real time. This platform integrates therapeutic activation with acoustic monitoring, providing a foundation for future feedback-guided focused ultrasound therapy.

The *in vivo* findings extend this platform to localized acoustic activation in orthotopic brain tumors following systemic administration. Detection of curcumin-positive engineered macrophages in tumor tissue, together with cavitation localized to the FUS-targeted region, supports the feasibility of combining cellular delivery with spatially controlled ultrasound exposure. Associations between ultraharmonic and broadband emissions and the proportion of curcumin-positive engineered macrophages suggest that acoustic measurements may provide a readout of macrophage-associated nanoparticle activity. Paired MRI analysis revealed significantly greater gadolinium enhancement in FUS-treated tumors at 12 and 18 minutes following contrast administration, suggesting increased tumor vascular permeability. Collectively, these observations link tumor-associated cellular delivery with localized acoustic activation and monitoring.

Several limitations should be considered. The small in vivo cohort limits assessment of reproducibility, and intratumoral drug release and therapeutic efficacy remain to be established. The contribution of intracellular confinement to the observed acoustic responsiveness also requires further mechanistic investigation. Furthermore, no detectable increase in bulk culture temperature was observed under the highest in vitro FUS exposure condition, suggesting that substantial bulk heating was unlikely. Nevertheless, localized or transient thermal effects cannot be excluded, and the individual contributions of stable and inertial cavitation to ultrasound-triggered drug release remain to be determined. Future development will extend the platform to primary macrophages and optimize maleimide surface density to improve intracellular loading while preserving carrier-cell function. Larger studies will address biodistribution, treatment safety, and therapeutic outcomes.

### Conclusion

Overall, this work demonstrates that packaging phase-change nanoparticles within macrophages integrate tumor-directed cellular transport with low-pressure acoustic activation and monitoring. Maleimide functionalization enhances cellular loading, while intracellular nanoparticles remain acoustically responsive at approximately 0.6 MPa at 500 kHz. Ultrasound-triggered drug release and glioma-cell killing in 2D co-cultures, together with macrophage accumulation and reduced tumor-associated fluorescence in a 3D BBB-on-a-chip model, support the platform’s delivery potential. Localized cavitation in orthotopic brain tumors further establishes the feasibility of acoustic activation following systemic administration. More broadly, intracellular packaging offers a design strategy for combining cellular transport, externally triggered release, and acoustic monitoring to advance image-guided drug delivery to brain tumors.

## Materials and methods

### Nanodroplet formulation

Ultrasound-responsive, drug-loaded perfluorocarbon nanodroplets were prepared by a modified nanoprecipitation method. Briefly, 5 mg of PLGA-PEG-MAL (Nanosoft Polymers, USA) was dissolved in 1 mL acetone (Millipore Sigma, USA), and the hydrophobic drug 1 mg Curcumin (Acros Organics, USA), or 1 mg propofol (2,6-Diisopropylphenol, Thermo Fisher Scientific, USA) was added to the organic phase (polymer = 5:1, w/w). PFOB (Thermo Fisher Scientific, USA) was then incorporated at 15 μg per milligram of polymer and vortexed until uniformly dispersed. The organic phase was rapidly introduced into 5 mL of 0.5% (w/v) poly (vinyl alcohol) (PVA, Thermo Fisher Scientific, USA) under continuous stirring, followed by probe sonication (20% amplitude, 5 s ON/2 s OFF duty cycle) for 1 min to generate drug-loaded nanodroplets. The suspension was stirred for 4 hours at room temperature to evaporate the organic solvent. Nanodroplets were collected by centrifugation (8,000 × g, 8 min), washed 2-3 times with Milli-Q water to remove residual solvent and unencapsulated drug, and resuspended after each wash. Larger aggregates were removed by centrifugation at 800 × g for 1 min, retaining the supernatant containing the nanodroplets. Purified nanodroplets were stored at 4 °C for short-term use or lyophilized for long-term storage.

### Nanodroplet characterization

Hydrodynamic size and zeta potential were measured using a Zetasizer Nano ZS (Malvern Panalytical, UK), reporting intensity-weighted size distributions. All size measurements were performed at 25°C in Milli-Q water at a nanoparticle concentration of approximately 0.1 mg/mL, and each reported value represents the mean ± standard deviation of three independent technical replicates. Zeta potential of unloaded nanoparticles, propofol-loaded nanoparticles, and curcumin-loaded nanoparticles were measured at 0.5 mg/mL in water at 25 °C (Fig S6). Encapsulation efficiency was quantified using a UV–Vis spectrophotometer (NanoDrop 2000, Thermo Scientific). Encapsulation efficiency (EE) of the loaded drugs was monitored by UV–Vis spectrophotometry following the standard methanol lysis method, calculated as:

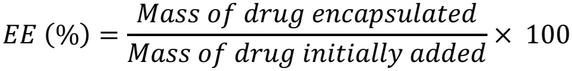

For analysis, 100 µL of each nanoparticle suspension was centrifuged to collect the pellet, which was subsequently dissolved in 100 µL methanol (Fisher Chemical, USA) to fully dissolve the polymeric nanoparticle and release the encapsulated components. Drug concentration was determined by measuring absorbance at 276 nm for propofol and 424 nm for curcumin and comparing to corresponding standard curves.

### Focused ultrasound

Freshly prepared nanodroplets were aliquoted into 1.5 mL microcentrifuge tubes and positioned 2.5 cm from the transducer. A focused ultrasound transducer (515-T500H750, FUS Instruments, Canada; 35 mm aperture, 500 kHz resonant frequency) was aligned to ensure that the nanoparticle suspension was within the focal region. Degassed water was used to couple ultrasound energy from the transducer to the sample. Stimuli were generated using a function generator (SDG1032X, Siglent Technologies, USA). For in-vitro experiments, FUS was applied at a fundamental frequency of 500 kHz using 50, 100, and 150 ms pulses delivered four times per second for a total duration of 60 seconds. Acoustic pressures at the sample location were set to 0.8, 1.0, and 1.5 MPa. These pulse durations and acoustic pressures were selected to systematically evaluate the dependence of drug release on ultrasound exposure parameters. The corresponding duty cycles were 20%, 40%, and 60% for burst lengths of 50, 100, and 150 ms, respectively. Bulk culture temperature was monitored during FUS exposure at the highest tested condition (500 kHz, 1.5 MPa, 150 ms burst length, 4 Hz, 60 s) to assess potential thermal effects. For GL261 cytotoxicity experiments, cells treated with curcumin-loaded nanoparticles were exposed to FUS at acoustic pressures of 1.0 or 2.0 MPa, and cell death was assessed 24 h after treatment. For human brain pericyte cytotoxicity experiments, cells treated with propofol-loaded nanoparticles were exposed to FUS at acoustic pressures of 1.0 or 2.0 MPa, and cell death was assessed 24 h after treatment.

For in-vivo experiments, FUS was delivered using the 500 kHz transducer with a burst length of 100 ms, a burst period of 500 ms, corresponding to a pulse repetition frequency of 2 Hz, and a free-field acoustic pressure of 1.0 MPa, calibrated in water prior to in vivo experiments. Ultrasound targeting was performed using MRI-derived tumor coordinates and the established experimental targeting setup.

### Drug release characterization

Ultrasound-triggered drug release was quantified using a hexane overlay as a release sink, following previously established methods described by Airan et al. and Wilson et al. All release experiments were performed at room temperature. For each measurement, 100 µL of hexane (Fisher Chemical, USA) was layered on top of 200 µL of nanoparticle suspension in a 1.5 mL microcentrifuge tube prior to sonication. Samples were then exposed to FUS as described above. After FUS exposure, 50 µL of hexane was collected, and the released drug was quantified by UV-Vis spectrophotometry (NanoDrop 2000, Thermo Scientific) against a standard curve of the respective drug in hexane. All release measurements were performed in triplicate for each pressure and burst-duration condition. Because this method measures only drug that partitions into the organic phase, it may underestimate total release. Percent release efficacy was defined as the fraction of drug released into hexane relative to the encapsulated amount using the formula:

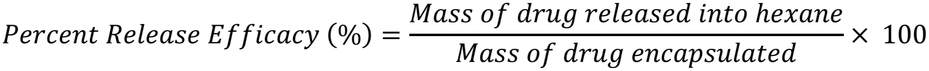

To quantify passive release, time-matched no-FUS controls were prepared identically to FUS samples (200 µL nanoparticle suspension overlaid with 100 µL hexane in a 1.5 mL microcentrifuge tube) and held at room temperature without sonication for 1, 2, and 3 min (n = 3 per time point). A 50 µL hexane aliquot was then collected and analyzed by UV–Vis spectrophotometry against the standard curve in hexane, as described above. Hexane from tubes containing no nanoparticles served as the blank.

### Macrophage uptake

For macrophage uptake studies, RAW 264.7 and J774A.1 macrophages (ATCC, USA) were seeded in T25 cell culture flasks at a density of 1-1.5 million cells per flask in 5 mL of DMEM supplemented with 10% (v/v) FBS and 100 U/mL penicillin-streptomycin and incubated at 37°C with 5% CO₂ for 48 hours to allow cell adherence and equilibration. Following this incubation period, culture media was removed and replaced with 1 mL of Dulbecco’s Modified Eagle’s Medium (DMEM, Thermo Fisher Scientific, USA) containing MAL-functionalized nanoparticles at a concentration of 20 μM. Cells were incubated for 1 hour at 37°C to allow enhanced thiol-maleimide mediated attachment and active endocytic uptake. After incubation, nanoparticle-containing media was removed and cells were washed 2–3 times with phosphate buffer solution (PBS, Thermo Fisher Scientific, USA) to eliminate uninternalized particles. Cells were detached by addition of 2.5 mL of 0.25% Trypsin-EDTA (Thermo Fisher Scientific, USA) and incubation for 5–10 minutes, followed by addition of 2.5 mL DMEM to neutralize enzymatic activity. The cell suspension was gently pipetted across the flask surface using a serological pipette to aid complete detachment, transferred to a 15 mL conical tube, and centrifuged at 150 × g for 5 minutes at room temperature to pellet the cells. The supernatant was carefully aspirated, and the cell pellet was resuspended in 2 mL DMEM. The resulting nanoparticle-loaded macrophage suspensions were collected immediately for subsequent flow cytometry and confocal microscopy analysis.

Macrophage viability was assessed using trypan blue at 0, 4, and 24 h after loading (CNP-loaded versus unloaded macrophages) and after FUS exposure (0.5 and 1.0 MPa, 60 s; unloaded macrophages and CNP-loaded macrophages). Time 0 was defined as immediately after loading or immediately after FUS as applicable. Data are mean ± SD of n = 3 independent replicates.

### In-vitro 2d co-culture studies

For co-culture experiments, GL261 glioma cells (The NIH/NCI DCTD Tumor Repository) were labeled with CellTracker Green CMFDA (Invitrogen, Thermo Fisher Scientific, USA), while macrophages were labeled with CellTracker Orange CMTMR (Invitrogen, Thermo Fisher Scientific, USA) according to the manufacturer’s instructions. Following fluorescent labeling, macrophages were loaded with CNPs as described in the uptake protocol. GL261 cells (5 × 10³ cells per condition) were combined with CNP-loaded macrophages at a macrophage-to-GL261 ratio of 10:1. The mixed cell suspension was exposed to FUS at the indicated acoustic pressures and subsequently plated in tissue culture-treated wells. Cells were cultured for 24 h following FUS exposure, after which GL261 viability was assessed by fluorescence imaging. Cytotoxicity was assessed post-FUS in GL261 cells (for curcumin-CNPs) and human brain pericytes (ScienCell Research Laboratories, USA; for propofol-CNPs) across three independent replicates with fluorescence imaging. Statistical comparisons were performed by one-way ANOVA with Tukey post-hoc correction (p < 0.05). RAW 264.7 macrophages loaded with CNPs were exposed to FUS at 0.5 and 1.5 MPa, and intracellular changes were visualized by confocal microscopy. Quantitative analysis of cavitation-induced particle expansion and drug release was performed in ImageJ using threshold-based segmentation of intracellular nanoparticles, with integrated fluorescence intensity measured on a per-cell basis across ultrasound conditions.

### BBB-on-a-chip fabrication and vascular network formation

A physiologically relevant BBB-on-a-chip platform was established using a microfluidic device format optimized for vascular self-assembly. Human astrocytes, pericytes, brain endothelial cells, and GFP-labeled 4T1 murine breast cancer cells were resuspended together in a fibrin hydrogel and seeded into the central channel of the microfluidic device [46] (Fig S2). The device was cultured under continuous interstitial flow for 7 to 10 days, during which endothelial cells self-organized into interconnected, perfusable microvascular networks surrounding the embedded 4T1 tumor cells, recreating a tumor-associated brain vascular microenvironment. To evaluate the tumor-homing capacity of engineered macrophages under physiologically relevant flow, Hoechst-labeled, CNP-loaded macrophages were introduced into the top media channel of the vascularized, GFP-4T1-seeded microfluidic device. A hydrostatic pressure gradient was applied to establish interstitial flow, driving macrophage transport from the top channel through the perfused vascular lumen toward the tumor-containing region. Macrophage localization and interaction with GFP-4T1 tumor cells were assessed by longitudinal epifluorescence microscopy at 0, 30, 60, and 120 minutes post-seeding, using a low-density 4T1 seeding condition (5K cells) to enable clear visualization of individual tumor cell fluorescence changes over time.

### Intracranial glioma model and in vivo treatment

Female C57BL/6 mice, approximately 20 weeks of age, were used for all in vivo experiments. Intracranial gliomas were established using GL261-Luc2 murine glioma cells. Mice were anesthetized and positioned in a stereotactic frame, and 2.0 × 10^4^GL261-Luc2 cells suspended in 4 µL of injection medium were implanted intracranially at approximately AP +1.0 mm, ML ±2.0 mm, and DV −2.5 mm relative to bregma. Bilateral tumors were generated to enable within-animal comparison of the focused-ultrasound-treated and contralateral control tumors. Animals were monitored until tumors were established and subsequently confirmed by MRI. For treatment, macrophages were loaded with curcumin-containing phase-change nanoparticles and labeled with VivoTrack 680 for subsequent detection. Approximately 5 × 10^6^macrophages suspended in 50 µL sterile saline were administered intravenously by tail-vein injection. Cells were allowed to circulate for approximately 4 h before FUS exposure. The tumor in the right hemisphere was sonicated, while the contralateral tumor served as an internal untreated control. All animal procedures were reviewed and approved by the Institutional Animal Care and Use Committee (IACUC) at Northeastern University (25-0413R: Focused ultrasound therapy for treating neurological disorders in mice) and were conducted in accordance with institutional guidelines for the ethical care and use of laboratory animals.

### Transmission electron microscopy

Nanoparticles were prepared for transmission electron microscopy (TEM; JEOL JEM 1010) using a negative staining method. Briefly, nanoparticle suspensions were diluted in ultrapure water and deposited onto carbon-coated copper grids, allowing adsorption for 1–2 min. Excess sample was removed by gentle blotting, and grids were rinsed with ultrapure water to minimize salt residues. Samples were negatively stained with 2% (w/v) uranyl acetate for 30–60 s to enhance contrast, followed by blotting and air drying under dust-free conditions. TEM imaging was performed at an accelerating voltage of 60 kV to evaluate nanoparticle size, morphology, and dispersion.

### Ultrasound imaging

Ultrasound imaging was performed using a VisualSonics Vevo F2 system (FUJIFILM VisualSonics, Toronto, Canada) equipped with a high-frequency linear array transducer (UHF29x, 15–29 MHz). Samples were placed in a custom agarose mold to ensure stable and reproducible placement during imaging. Ultrasound data were acquired at 4% and 12% transmission power at a 30 fps frame rate under standardized imaging settings. Both B-mode and nonlinear contrast mode images were acquired for each condition to capture structural morphology and phase-change contrast enhancement respectively. Contrast quantification from F2 images was performed in ImageJ by measuring mean grayscale intensity within manually defined regions of interest corresponding to each sample, as described in the ImageJ Analysis section.

### Passive cavitation detection

Passive cavitation data were acquired using a passive cavitation detector (FUS Instruments, Canada) positioned confocally with the FUS transducer to capture acoustic emissions generated during sonication. Raw radiofrequency signals were recorded during FUS exposure and transferred offline for post-processing. Frequency spectra were computed in MATLAB (MathWorks, Natick, MA, USA) via fast Fourier transform of the acquired time-domain signals, and spectral amplitude was expressed in decibels (dB) as a function of normalized frequency (*f*/*f*_0_, where *f*_0_ = 500 kHz). Spectral features were evaluated across defined frequency bands corresponding to the sub-harmonic (*f*/*f*_0_ = 0.5), fundamental (*f*/*f*_0_ = 1.0), ultraharmonic (*f*/*f*_0_ = 1.5), second harmonic (*f*/*f*_0_ = 2.0), and third harmonic (*f*/*f*_0_ = 3.0) components, as well as the broadband noise floor across the full measured frequency range, to distinguish stable from inertial cavitation activity. CNP-loaded macrophages were compared against a cell-only control at each pressure condition. All measurements were performed across three independent experimental replicates; representative spectra are shown in Figure 5B–D. For the in vivo analysis, ultraharmonic and broadband acoustic metrics recorded during tumor sonication were quantified for each animal and correlated with the percentage of curcumin-positive engineered macrophages recovered from the corresponding tumor by flow cytometry.

### Microscopy

Fluorescence microscopy was used to visualize cellular uptake, intracellular localization, and co-culture interactions. Intracellular localization of CNPs was confirmed by confocal fluorescence microscopy using a Zeiss LSM 880 system. Co-culture experiments were imaged using a Zeiss Axio Observer 7 inverted fluorescence microscope equipped with a 63× oil-immersion objective. All images were acquired using identical acquisition settings across experimental groups and processed using ImageJ (NIH) for qualitative and quantitative analysis where indicated.

### Tissue collection and preparation for flow cytometry

For cellular analysis, animals were euthanized approximately 24 h after FUS treatment. The brain was removed and dissected into the FUS-treated tumor, contralateral control tumor, left hypothalamic/background brain region, and right hypothalamic/background brain region. For organ-distribution analysis, the liver, spleen, and heart were collected alongside the brain tissue and processed into single-cell suspensions for flow-cytometric quantification of immune-cell populations and administered engineered macrophages. Tissues were mechanically dissociated into single-cell suspensions. Cell suspensions were filtered through 40 µm cell strainers, washed, and resuspended in flow-cytometry staining buffer. Red-blood-cell lysis was performed when required using ACK Lysis buffer (Thermo Scientific).

### Flow cytometry

Cellular uptake was quantified by flow cytometry. Cells were harvested, washed with PBS, and resuspended for analysis. Data were acquired on a Beckman Coulter CytoFlex S flow cytometer equipped with four lasers (405, 488, 561, and 638 nm) and 13-color detection capability. A minimum of 10,000 events were recorded per sample. Standard gating strategies were applied to exclude debris and doublets prior to analysis. Flow cytometry data were analyzed using FlowJo v10.8.1 (BD Biosciences). For in vivo studies, the FUS-treated tumor, contralateral control tumor, and corresponding left and right brain regions were collected 24 h after treatment and processed into single-cell suspensions. Leukocytes were identified using CD45 staining, and myeloid populations were further characterized using CD11b, Ly6G, and F4/80. Administered macrophages were identified by VivoTrack 680 fluorescence, while curcumin-positive engineered macrophages were identified based on combined VivoTrack and curcumin fluorescence. Gates were established using unstained brain-cell controls and compensation controls and were applied consistently across all tissue samples. Cell counts and population frequencies were quantified for each anatomical region and used for comparison with the corresponding acoustic measurements. For organ-distribution analysis (n = 4 animals), cell counts and population frequencies were determined for CD11b+Ly6G+ neutrophils, CD11b+Ly6G− myeloid cells, F4/80+ macrophages, VivoTrack-positive engineered macrophages, and curcumin-positive engineered macrophages across the collected tissues. Population frequencies were calculated relative to their corresponding parent gates.

### Magnetic resonance imaging

MRI was performed before and following FUS treatment to characterize tumor anatomy and assess changes in contrast enhancement. Imaging included T2-weighted TurboRARE, T2*-weighted, and T1-weighted sequences. T2-weighted images were used for tumor localization and anatomical assessment, whereas T2*-weighted images were used to evaluate susceptibility-related changes following treatment. For assessment of contrast delivery, T1-weighted images were acquired before and following intravenous administration of a gadolinium-based contrast agent at a dose of 0.25 mL/kg. Postcontrast T1-weighted images were acquired serially at approximately 6, 12, and 18 min after contrast administration. Regions of interest were manually defined over the control and FUS-treated tumors using the same anatomical boundaries across time points. Tumor signal intensities were corrected by subtracting the corresponding background signal intensity from both pre-contrast and post-contrast measurements. The change in background-corrected signal intensity was calculated as:

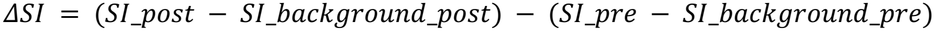

where *SI*_*post* and *SI*_*pre* represent the post-contrast and pre-contrast tumor signal intensities, respectively, and *SI*_*background* represents the corresponding background signal intensity in post and pre contrast images.

MRI was performed using a Bruker BioSpec 3T preclinical MRI system (Bruker BioSpin) at the Institute for Chemical Imaging of Living Systems, Northeastern University.

### ImageJ analysis

Quantitative analysis of microscopy data was performed in ImageJ. Individual cells were outlined manually using region-of-interest (ROI) tools, and mean fluorescence intensity for each ROI was measured. To minimize potential bias, ROI selection was performed by an analyst blinded to experimental group assignments. For each condition, fluorescence values from 5–8 cells were collected and averaged, providing a quantitative comparison to the control group.

### Statistical analysis and figure preparation

All statistical analyses were performed using GraphPad Prism (version 9.1.2). Data are presented as mean ± standard deviation (SD) or standard error of the mean (SEM), as specified in the individual figure legends. For MRI contrast analysis, gadolinium-associated signal-intensity enhancement in FUS-treated tumors was compared with contralateral control tumors from the same animals using paired, two-tailed t-tests at each postcontrast time point (6, 12, and 18 min). The Holm–Šídák method was applied to correct for multiple comparisons across the three time points. For flow-cytometry analysis, differences among experimental groups were assessed using ordinary one-way analysis of variance (ANOVA) followed by Tukey’s multiple-comparisons test, performed separately for total macrophages, engineered macrophages, and curcumin-positive engineered macrophages. Linear regression analysis was used to evaluate associations between the percentage of curcumin-positive engineered macrophages and acoustic emission metrics. The coefficient of determination (R²) and corresponding p-value were reported for each relationship. Statistical significance was defined as p < 0.05, with adjusted p-values used where multiple-comparisons corrections were applied. Statistical significance is indicated by *, **, ***, and ****, corresponding to p < 0.05, 0.01, 0.001, and 0.0001, respectively. Schematic illustrations were created using BioRender (BioRender.com). Figure assembly and graphical editing were performed using Inkscape (version 1.4.3; Inkscape Project, inkscape.org).

## Abbreviations

ADV: acoustic droplet vaporization
ANOVA: ranalysis of variance
BBB: blood–brain barrier
BTB: blood–tumor barrier
CNP: curcumin-loaded nanoparticle
DLS: rdynamic light scattering
DMEM: Dulbecco’s modified Eagle medium
EE: rencapsulation efficiency
FBS: rfetal bovine serum
FUS: rfocused ultrasound
GFP: rgreen fluorescent protein
MAL: rmaleimide
MRI: rmagnetic resonance imaging
NP: rnanoparticle
PBS: phosphate-buffered saline
PCD: rpassive cavitation detection
PCI: rpassive cavitation imaging
PDI: rpolydispersity index
PEG: poly(ethylene glycol)
PFOB: rperfluorooctyl bromide
PLGA: poly(lactic-co-glycolic acid)
PNP: propofol-loaded nanoparticle
PRF: rpulse repetition frequency
PVA: poly(vinyl alcohol)
ROI: rregion of interest
SD: rstandard deviation
SEM: standard error of the mean
SI: rsignal intensity
TEM: rtransmission electron microscopy
tdT: rtdTomato
UV–Vis: ultraviolet–visible spectroscopy.

## Competing interests

T.S. and P.M. declare that two provisional patent applications (64/103,802 and 64/212,563) related to the technology described in this manuscript have been filed. The authors declare no other competing financial interests.

## Acknowledgements

The authors acknowledge the research facilities and technical support provided by Boston Electron Microscopy Center and the Institute for Chemical Imaging of Living Systems (RRID:SCR_022681) of Northeastern University.

## Funding

T.S. discloses support from the National Institutes of Health (NIH, R35GM160097), MathWorks Microgrant, Northeastern College of Engineering and Institute for Chemical Imaging of Living Systems at Northeastern University. G.D. discloses support from the NIH (R01HL162908) and National Aeronautics and Space Administration (NASA, 21-3DTMPS_2-0037).

