## Supporting Information for "Macrophage-Packaged Phase-Change Nanoparticles Enable Low-Pressure Ultrasound Activation and Image-Guided Drug Delivery to Brain Tumors"

*Corresponding author. Email: t.sun@northeastern.edu

#### Thiol-mediated uptake facilitated by mal functionalization in J774a.1 cells

To evaluate whether maleimide-mediated macrophage loading is generalizable beyond a single cell line, the same uptake experiments were performed in J774A.1 murine macrophages, an independently derived macrophage line with distinct phagocytic characteristics relative to RAW 264.7 cells. Dose-dependent uptake was similarly observed in J774A.1 cells, with flow cytometry revealing systematic increases in cellular fluorescence intensity across the 5, 10, and 15 µM CNP concentration range, confirming that particle internalization in this line is likewise titratable by dose. In J774A.1 macrophages, MAL-functionalized CNPs produced the highest uptake, with 98.3 ± 0.3% fluorescence-positive cells. MAL-deficient CNPs showed 26.2 ± 16.4%, and cysteine-blocked CNPs, in which MAL groups were pre-quenched with cysteine, showed 68.6 ± 1.4%. MAL functionalization therefore increased uptake relative to both control conditions. However, unlike in RAW 264.7 cells, where cysteine-blocked CNPs showed uptake similar to MAL-deficient CNPs (14.1% and 16.6%), cysteine-blocked CNPs in J774A.1 cells retained substantial uptake. This indicates that thiol-maleimide binding contributes to, but is not the only determinant of, uptake in J774A.1 cells, and that additional cell-line-specific uptake pathways are likely involved. Confocal microscopy of J774A.1 cells corroborated these findings, with MAL-CNP treated cells displaying bright punctate intracellular fluorescence in contrast to near-background signal in control formulations. These findings demonstrate that MAL functionalization enhances nanoparticle uptake in both RAW264.7 and J774A.1 macrophages, although the contribution of thiol–maleimide interactions differs between the two cell lines. For translational applications, this broadens the potential carrier cell repertoire, allowing the most clinically relevant immune cell population to be selected based on the target disease microenvironment, whether tumor-associated macrophage recruitment in solid tumors, monocyte infiltration at sites of neuroinflammation, or macrophage accumulation in chronic inflammatory lesions.

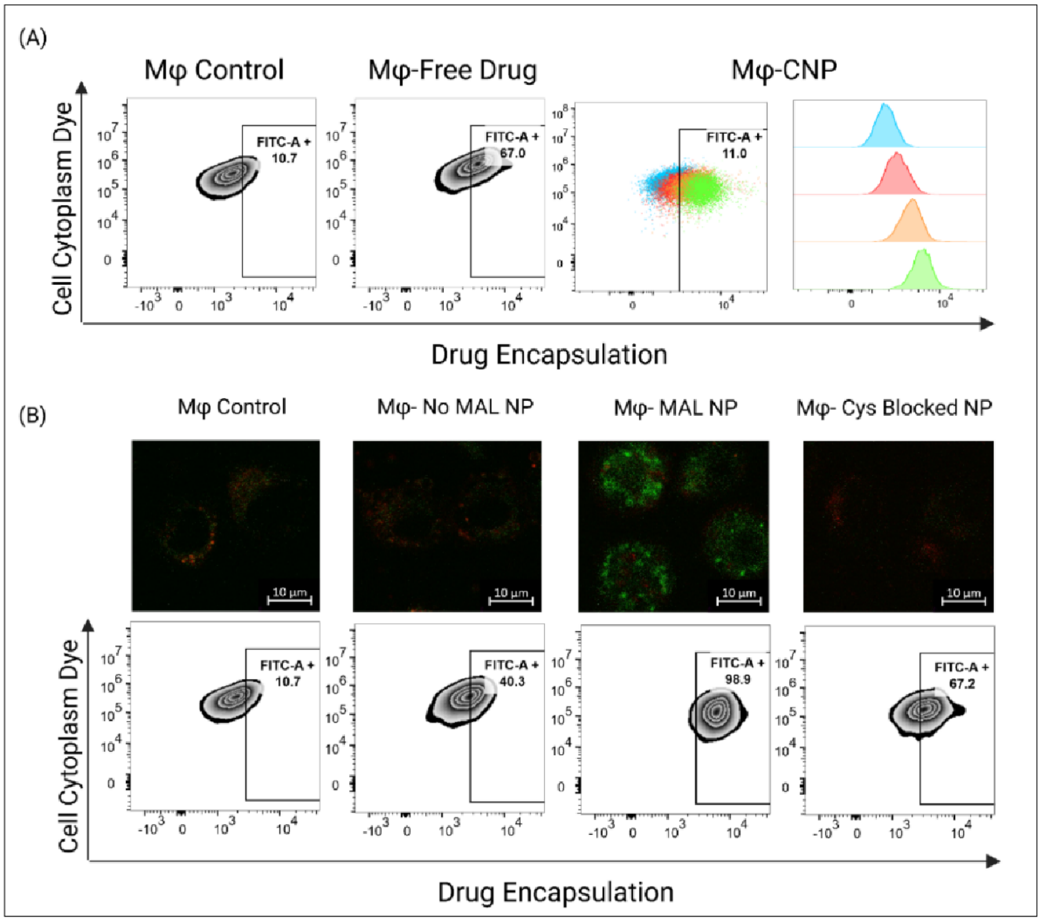


Figure S1: Macrophage uptake and internalization of nanoparticles. (A) Representative flow cytometry analysis of increased CNP uptake by J774a.1 macrophages. (B) Effect of maleimide functionalization on macrophage uptake, as quantified by flow cytometry and representative microscopy images.

Abbreviations: CNP, curcumin-loaded nanoparticle; FITC-A, fluorescence signal area in the fluorescein isothiocyanate detection channel; MAL, maleimide; NP, nanoparticle.

#### BBB-on-a-chip fabrication and vascular network formation

Human astrocytes, pericytes, brain endothelial cells, and GFP-expressing 4T1 murine breast cancer cells were co-embedded within a fibrin hydrogel and introduced into the central channel of the microfluidic device to study macrophage homing in a 3-D Culture. This dynamic microfluidic platform provides a critical intermediate step before in vivo studies by enabling rapid optimization of drug delivery and focused ultrasound parameters under physiologically relevant conditions

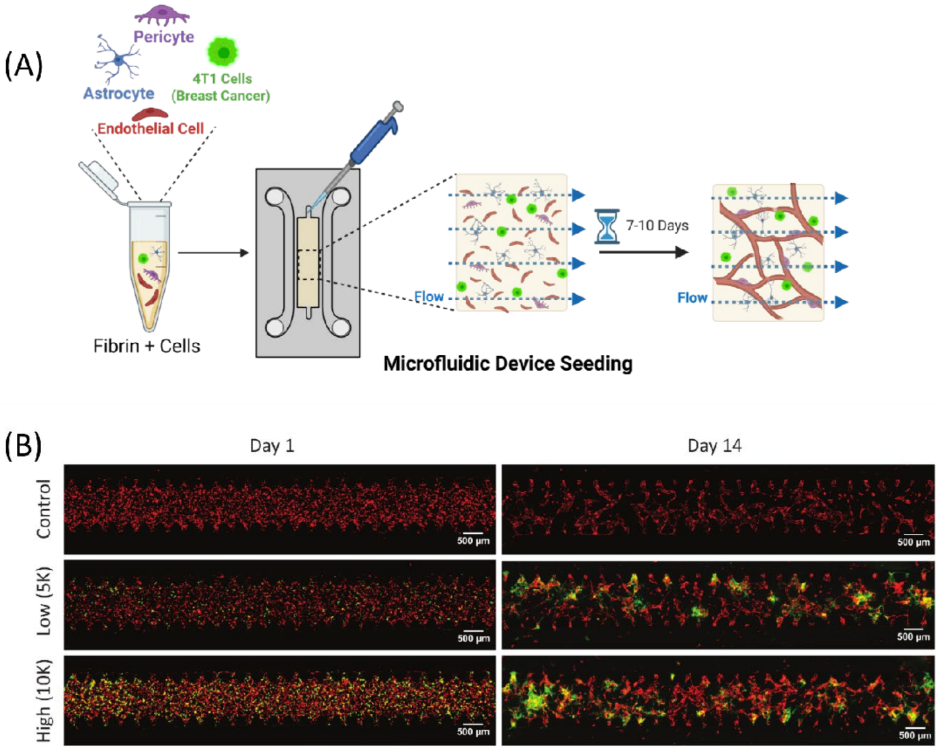


Figure S2: (A) Schematic of the vascularized BBB-on-a-chip model containing GFP-4T1 tumor cells. (B) Representative epifluorescence images of control, low-density (Low 4T1, 5,000 cells/mL), and high-density (High 4T1, 10,000 cells/mL) tumor-seeded microfluidic devices at day 1 (left) and day 14 (right) of culture, showing tdTomato (tdT)-labeled human brain endothelial cells (red) and green fluorescent protein (GFP)-expressing 4T1 tumor cells (green) organized into a perfused vascular network. Different contrast post-processing adjustments were applied to day 1 and day 14 images to accommodate increased fluorescence from tumor aggregate regions.

Abbreviations: BBB, blood–brain barrier; GFP, green fluorescent protein; tdT, tdTomato.

### Passive drug release in the absence of FUS from Curcumin and Propofol loaded nanoparticles

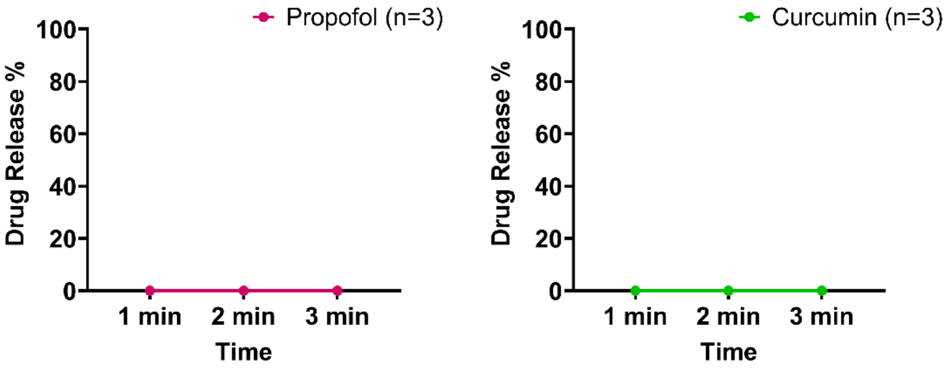


Figure S3: Passive drug release in the absence of FUS. Propofol and Curcumin loaded nanoparticles were layered with hexane and held at room temperature for 1, 2, or 3 min without sonication. UV–Vis absorbance of the hexane phase at 276 and 424 nm was indistinguishable from the hexane blank at all time points ($n = 3$; mean ± SD).

Abbreviations: FUS, focused ultrasound; SD, standard deviation; UV–Vis, ultraviolet–visible spectroscopy.

**Macrophage and macrophage+CNP viability**

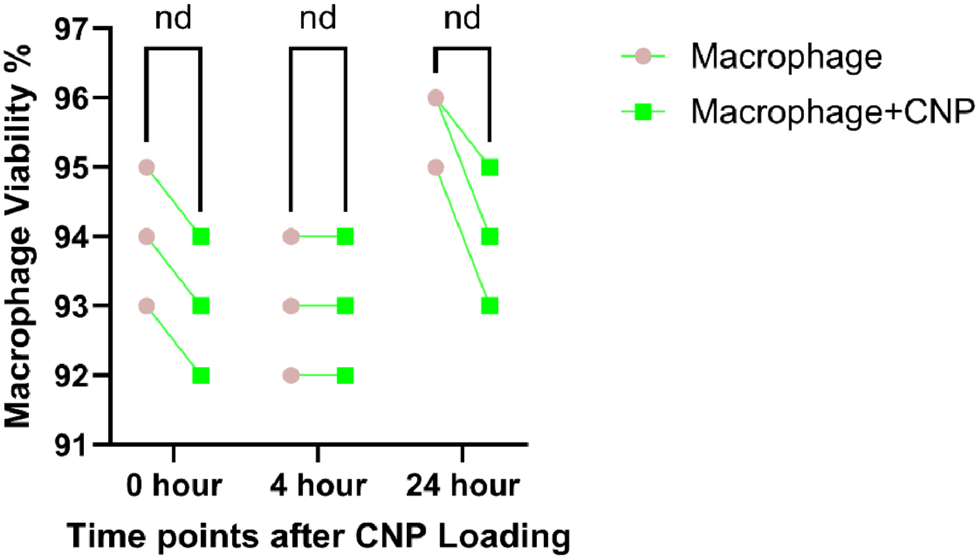


Figure S4: Viability of macrophages after CNP loading. Viability of unloaded RAW 264.7 macrophages (Macrophage) and curcumin nanoparticle (CNP)-loaded macrophages (Macrophage+CNP) measured at 0, 4, and 24 h after CNP loading using trypan blue exclusion. Lines connect paired measurements from the same experiment ($n = 3$ independent replicates per time point). Viability remained above 92% in all groups. nd, no significant difference (statistical test: Unpaired t test with Welch correction, $p > 0.05$).

Abbreviations: CNP, curcumin-loaded nanoparticle; nd, no significant difference.

#### Viability of macrophages after FUS exposure

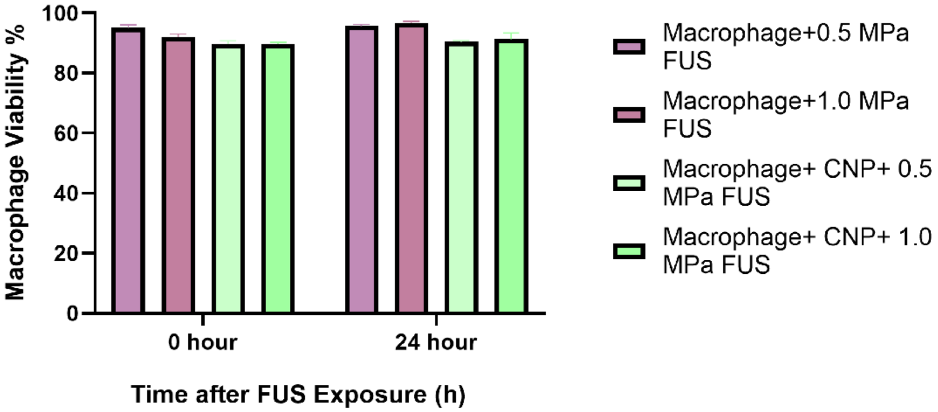


Figure S5: Viability of RAW 264.7 macrophages without CNPs (purple) and CNP-loaded macrophages (green) measured at 0 h and 24 h after exposure to FUS at 0.5 MPa (light) or 1.0 MPa (dark) (500 kHz, 100 ms Burst Length, PRF = 4 Hz, 60 s), using Trypan blue exclusion. CNP-loaded macrophages retained viability of approximately 90% at both time points. Data are mean ± SD (n = 3).

Abbreviations: CNP, curcumin-loaded nanoparticle; FUS, focused ultrasound; PRF, pulse repetition frequency; SD, standard deviation.

### Zeta potential of nanoparticle formulations

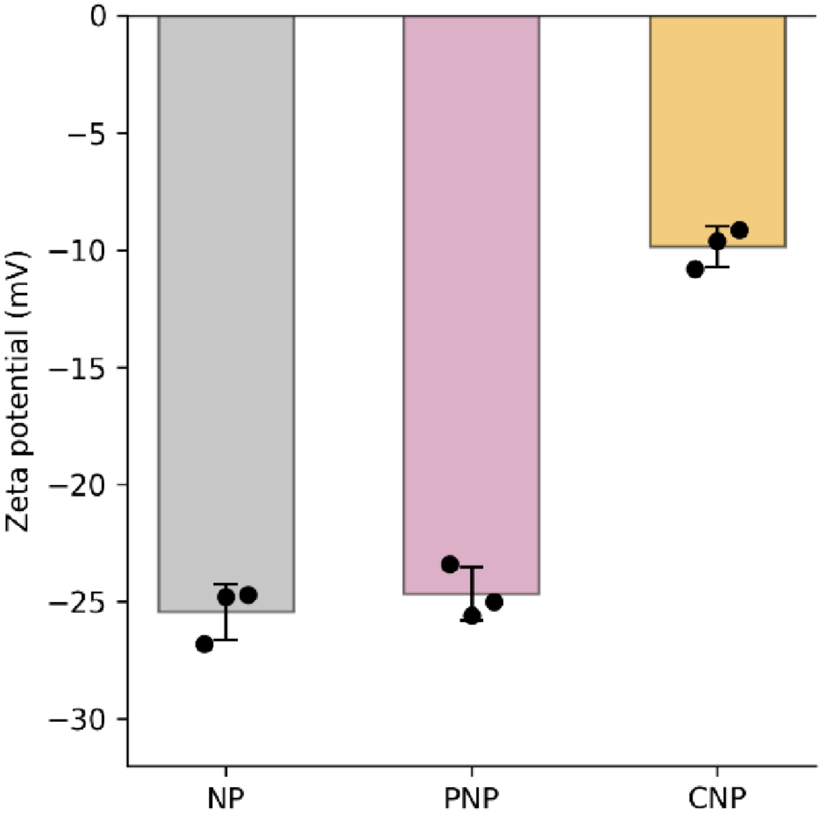


Figure S6: Zeta potential of unloaded nanoparticles (NP), propofol-loaded nanoparticles (PNP), and curcumin-loaded nanoparticles (CNP) at 0.5 mg/mL in water at 25 °C. Points represent individual technical measurements, and bars show mean ± SD (n = 3 technical replicates per formulation).

Abbreviations: CNP, curcumin-loaded nanoparticle; NP, nanoparticle; PNP, propofol-loaded nanoparticle; SD, standard deviation.

#### Tissue distribution of engineered macrophages and immune-cell populations

To further evaluate the tissue distribution of systemically administered engineered macrophages, flow-cytometric analysis was performed on the FUS-treated tumor, left and right hypothalamic regions, liver, heart, and spleen approximately 24 h following FUS treatment (n = 4 animals; Fig. S7). Immune-cell populations were characterized by quantifying CD11b+Ly6G+ neutrophils, CD11b+Ly6G− myeloid cells, and F4/80+ macrophages, while administered engineered macrophages were identified by VivoTrack fluorescence and intracellular curcumin-associated signal. VivoTrack-positive engineered macrophages were detected across all analyzed tissues, with relatively higher cell counts observed in the FUS-treated tumor and spleen. Curcumin-positive engineered macrophages were also detected in the tumor and peripheral organs, indicating the presence of administered macrophages carrying curcumin-associated fluorescence following systemic delivery. Both absolute cell counts and population frequencies varied across tissues, reflecting differences in immune-cell composition and engineered macrophage distribution. These findings provide preliminary characterization of the tissue-level distribution of engineered macrophages and associated curcumin fluorescence, although they do not independently establish preferential tumor targeting or nanoparticle biodistribution.

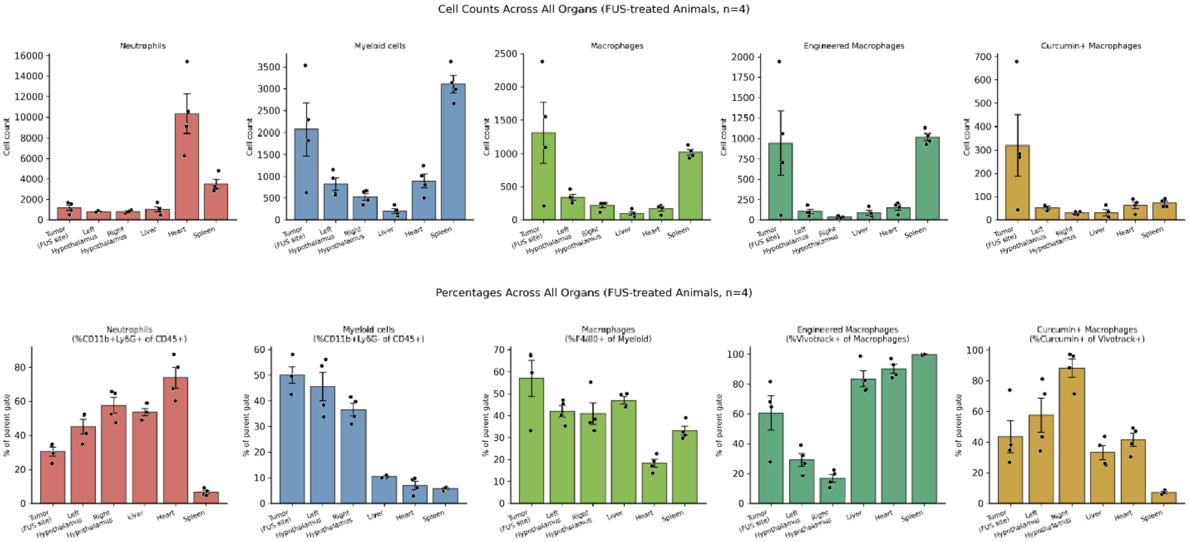


Figure S7: Organ distribution of engineered macrophages and immune-cell populations in FUS-treated GL261-bearing mice. (A) Flow-cytometric cell counts of neutrophils, myeloid cells, macrophages, VivoTrack-positive engineered macrophages, and curcumin-positive engineered macrophages in the FUS-treated tumor, left and right hypothalamic regions, liver, heart, and spleen. (B) Corresponding frequencies of CD11b+Ly6G+ neutrophils and CD11b+Ly6G− myeloid cells within the CD45+ population, F4/80+ macrophages within the myeloid population, VivoTrack+ engineered macrophages within the macrophage population, and curcumin-positive cells within the VivoTrack+ engineered macrophage population. Samples were collected approximately 24 h after FUS treatment (n = 4 animals). Individual dots represent independent animals; bars represent mean ± SEM.

Abbreviations: CD, cluster of differentiation; FUS, focused ultrasound; SEM, standard error of the mean.

#### In vitro and in vivo acoustic characterization of CNP-loaded macrophages at 1.0 MPa at 4 hour timepoint

To evaluate acoustic responsiveness, CNP-loaded macrophages were characterized using passive cavitation detection (PCD) under in vitro and in vivo conditions. In vitro PCD measurements at the 4-hour post-macrophage uptake time point demonstrated characteristic harmonic and ultraharmonic emissions at 1.0 MPa compared with cell-only controls. Similarly, in vivo PCD measurements performed at 1.0 MPa approximately 4 hours after systemic macrophage administration demonstrated detectable acoustic emissions at the targeted region. Together, these findings provide evidence of macrophage-associated acoustic responsiveness under the investigated conditions, although they do not independently establish long-term intracellular nanoparticle stability.

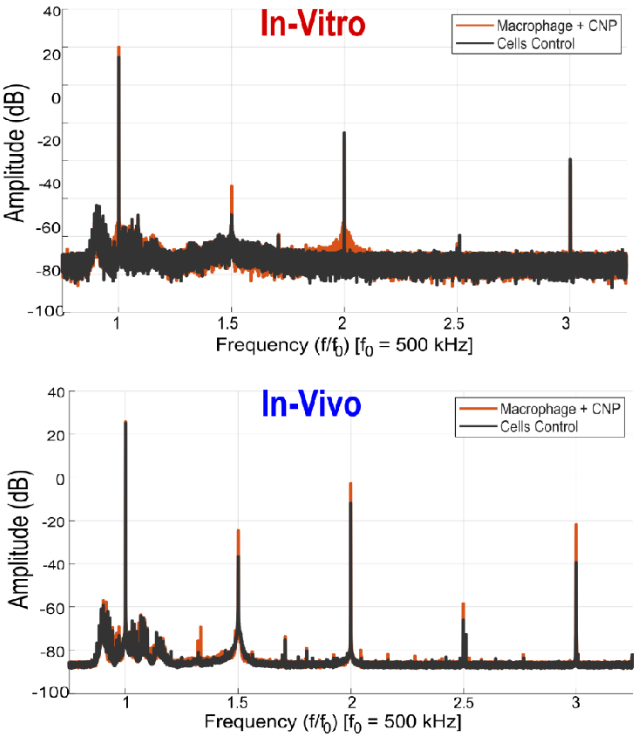


Figure S8: In vitro and in vivo acoustic characterization of CNP-loaded macrophages at 1.0 MPa. Representative PCD frequency spectra comparing CNP-loaded macrophages (orange) with cell-only controls (black) under in vitro and in vivo conditions. In vitro measurements were obtained at the 4-hour post-macrophage uptake time point, whereas in vivo measurements were acquired during FUS exposure approximately 4 hours after systemic macrophage administration. All acoustic measurements were performed at a free-field pressure of 1.0 MPa and a frequency of 500 kHz. Harmonic and ultraharmonic emissions demonstrate acoustic activity under both experimental conditions.

Abbreviations: CNP, curcumin-loaded nanoparticle; dB, decibel; FUS, focused ultrasound; PCD, passive cavitation detection.

### Comparative acoustic characterization of free CNPs and CNP-loaded macrophages

To evaluate the effect of macrophage loading on nanoparticle acoustic responsiveness, pressure-ramping experiments were performed comparing free CNPs and CNP-loaded macrophages at 500 kHz over an acoustic pressure range of 0.5–1.5 MPa. The CNP concentrations in both the samples were maintained the same. CNP-loaded macrophages exhibited substantially higher broadband, harmonic, and ultraharmonic emission energies compared with free CNPs across the investigated pressure range (Fig. S9). Notably, ultraharmonic emissions increased markedly beginning at approximately 0.7 MPa in CNP-loaded macrophages, whereas free CNPs exhibited minimal ultraharmonic activity throughout the pressure range. Broadband and harmonic emissions also increased progressively with acoustic pressure in CNP-loaded macrophages. These findings demonstrate enhanced acoustic responsiveness in macrophage-associated CNPs compared with free CNPs under the tested conditions.

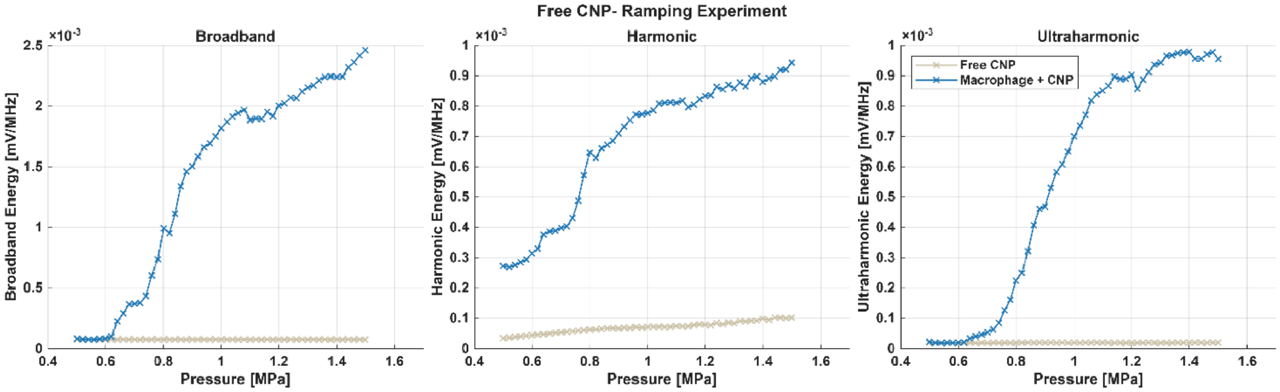


Figure S9: Comparative pressure-dependent acoustic characterization of free CNPs and CNP-loaded macrophages. Passive cavitation measurements comparing free curcumin-loaded nanoparticles (CNPs; beige) and CNP-loaded macrophages (blue) at 500 kHz over an acoustic pressure range of 0.5–1.5 MPa. Broadband (A), harmonic (B), and ultraharmonic (C) emission energies are plotted as functions of acoustic pressure. CNP-loaded macrophages exhibited substantially greater acoustic emissions than free CNPs under the tested conditions, with a pronounced increase in ultraharmonic activity beginning at approximately 0.7 MPa.

Abbreviations: CNP, curcumin-loaded nanoparticle.
